# Spec2Track: Compiling Multimodal Specifications into Deterministic Behavior-Tracking Software

**DOI:** 10.64898/2026.12.06.771725

**Authors:** Ji-Kang Chen, Xiayingfang Song, Chin-I Lin, Jenna Krizan, Alaina Bertram, Takeshi Yoshimatsu, Martha Bagnall, Daniel Kerschensteiner

## Abstract

Accurate behavior tracking at scale is critical to systems neuroscience and ethology, yet turning videos into calibrated, physically grounded measurements remains fundamentally constrained. Supervised pose estimators require extensive manual labeling and ignore assay physics, classical computer-vision pipelines require time-consuming specialist engineering, and running foundation models on video remains too brittle, stochastic, and costly for large-scale experiments. Here we resolve these trade-offs with Spec2Track, an open-source, specification-driven compilation framework that decouples multimodal AI reasoning from deterministic physical measurement. Biologists formalize arena geometry, optics, anatomy, and experimental invariants in a structured two-layer specification paired with 2–3 raw videos and zero pose labels. Invoked once during development and refined through closed-loop visual review, a multimodal large language model (MLLM) compiles those constraints into frozen classical vision software carrying no neural weights, stochastic calls, or network dependencies. Across 10 assays spanning mice, fat-tailed dunnarts, and zebrafish—covering 3D arenas, infrared pupillometry, 500 fps kinematics, and predator–prey interactions—tracking decomposes into seven shared conceptual and algorithmic stages onto which five independent MLLMs converge when guided by these specifications without solver prescriptions. Benchmarked across 3.19 million frames against DeepLabCut, SLEAP, SuperAnimal, SAM 2.1, and blinded three-rater human annotations, Spec2Track matches human localization accuracy and biological endpoints, wins 91.9% of contested disagreements against supervised networks without a single labeled frame, and eliminates physically impossible failures (out-of-arena snaps, through-wall teleports, and empty-arena hallucinations) without losing coverage. Frozen trackers run offline on one CPU core at up to 1,202 fps (median 76.8 fps) with bit-identical repeatability, $0 marginal cost, and zero-code stage-by-stage visual auditing and editing—showing how grounding compile-time AI in experimental physics and shared domain structure yields scalable, auditable, permanently reproducible scientific software.

## Introduction

Quantitative video-based behavior tracking is central to systems neuroscience and ethology [1–4]. Biological conclusions rarely rest on raw pixel coordinates; they depend on calibrated physical and task-level readouts such as spatial occupancy, posture and gaze kinematics, response latencies, and behavioral state transitions [5, 6]. These endpoints are disproportionately sensitive to localized failures—brief dropouts or reflection snaps during rapid movements, small shifts across zone boundaries, or uncorrected perspective distortion near arena edges—that scarcely register in session-wide tracking averages but bias biological measurements [5, 7, 8]. Reliable tracking therefore requires understanding experimental context and enforcing the physical invariants of an assay rather than fitting local pixel appearance alone.

Existing tracking paradigms trade manual annotation burden against vision-engineering complexity. Supervised and semi-supervised pose estimators—including DeepLabCut [9, 10], SLEAP [11], Lightning Pose [7], human-in-the-loop extensions such as vmTracking [12], and 3D multi-view pipelines such as Anipose [13] and DANNCE [14]—achieve strong keypoint precision after labeling, but require manual annotation, GPU compute, and repeated retraining across camera, crop, or illumination changes. More fundamentally, frame-wise convolutional detectors operate on local pixel appearance without understanding experimental context or physical invariants. Because they cannot absorb natural-language descriptions of an assay—such as 3D wall overhang, mirror reflections, synchronization flashes, or absent-animal states— confidence thresholding is trapped between discarding valid frames and admitting physically impossible outliers. Classical computer-vision pipelines—such as Ctrax [15], ToxTrac [16], ezTrack [17], modular OpenCV frameworks like Bonsai [18], or custom OpenCV scripts—can encode such context explicitly and run deterministically on CPUs without training labels, yet implementing distortion calibration, glare suppression, anatomical polarity, and state logic for each assay is time-consuming and demands vision-engineering expertise rarely available in biology laboratories.

Recent work has sought to bypass per-assay labeling with runtime foundation models and multimodal agents, including multi-species pose estimators (SuperAnimal [19]), promptable video segmenters and embedding pipelines (SAM 2, SAM2Mice, and Detail [20–22]), vision-language and natural-language behavioral interfaces (AmadeusGPT, MouseGPT, and Live Mouse Tracker MCP [23–25]), and autonomous behavioral agents (BehaveAgent [26]). Off-the-shelf generative video models can now perform few-shot visual in-context learning for pose estimation and segmentation [27], raising whether runtime generalists should replace narrow specialists. Yet inference-time generalists remain ill-suited to quantitative neuroethology: zero-shot pose and segmentation models omit 3D calibration and stimulus synchronization and falter under lighting shifts or occlusion, while generative video models still incur higher errors, prohibitive per-minute API costs, short-clip frame-rate limits, sampling variance, and post-hoc coordinate extraction [27]. Accurate tracking at the scale of modern behavioral experiments—spanning large animal cohorts, multi-hour recordings, 500 Hz kinematics, and cross-lab reproducibility [28, 29]—instead demands fast, deterministic, offline execution.

Here, we resolve this specialist-versus-generalist dichotomy with **Spec2Track**, an open-source framework that invokes a multimodal large language model (MLLM) generalist *once during development* to compile experimental specifications into a frozen, deterministic classical computer-vision specialist. Because text alone rarely conveys subtle visual conventions without visual grounding [27], Phase 1 pairs a two-layer specification—a fixed engineering protocol plus a seven-section assay description—with inspect-first review of 2–3 raw development videos, automated self-quality-control diagnostics, and brief natural-language feedback, using zero manual pose labels and prescribing zero specific vision algorithms. Once frozen (Phase 2), the standalone Python script carries no neural weights, random-number calls, or network dependencies and runs offline on standard CPUs via an embedded GUI or batch CLI.

Spec2Track exploits a structural regularity: behavioral video tracking—across single-animal assays and extending modularly to two-animal interactions—decomposes into recurring classical vision subproblems spanning synchronization, metric and 3D calibration, background modeling, distractor masking, anatomical landmarking, topologically constrained temporal inference, and kinematic self-QC. Grounding prompts in experimental physics rather than solver recipes lets independent MLLMs converge onto this shared architecture while compiling physical priors directly into the frozen tracker, preventing out-of-arena snaps, cross-wall teleports, and empty-arena hallucinations by construction.

We validate Spec2Track across 10 standalone trackers spanning three vertebrate species—mice, fat-tailed dunnarts, and larval and adult zebrafish—and 3.19 million frames (61 recordings) benchmarked against custom DeepLabCut/SLEAP models, zero-shot SuperAnimal-TopViewMouse and SAM 2.1 baselines, and blinded three-rater human annotations. Spec2Track matches human-level accuracy and biological endpoints, wins over 91% of blinded disagreement adjudications against supervised networks, eliminates physically impossible failures without sacrificing coverage, and runs byte-identically on one CPU core at up to 1,202 fps and $0 marginal cost. Prospective ablations and a five-MLLM benchmark isolate the contributions of structured specifications and visual feedback while delineating where neural detectors still excel, complemented by assay-adaptive visual auditing (review_tracked_video.py) and trajectory editing (edit_tracked_video.py) tools.

## Results

### Compiling natural-language specifications into frozen classical trackers

Spec2Track separates multimodal reasoning during development from deterministic execution during analysis (Fig 1A). In Phase 1, an experimentalist pairs a natural-language assay specification with 2–3 raw development videos—using zero manual pose labels—and invokes a multimodal large language model (MLLM) once at compile time. The MLLM first inspects raw frames sampled across lighting and behavioral epochs, writes standalone classical computer-vision code, and generates visual self-quality-control (self-QC) overlays of calibration, frame spot-checks, and trajectory traces. The experimentalist reviews tracked videos and intermediate processing stages in an interactive viewer (review_tracked_video.py) and returns brief plain-English feedback rather than manual coordinates. Once validated across the development videos, the tracker is frozen alongside its specification. Automated code inspection using Python’s abstract syntax tree (AST) confirms that frozen scripts rely exclusively on standard CPU scientific libraries (OpenCV, NumPy, SciPy, pandas, Matplotlib, and Pillow), with no neural-network, random-number, or network dependencies. In Phase 2, the frozen tracker runs offline on unseen recordings via a graphical interface or command-line batch mode, producing repeatable trajectories and annotated videos with optional manual correction of rare edge cases (edit_tracked_video.py).

**Fig 1.**
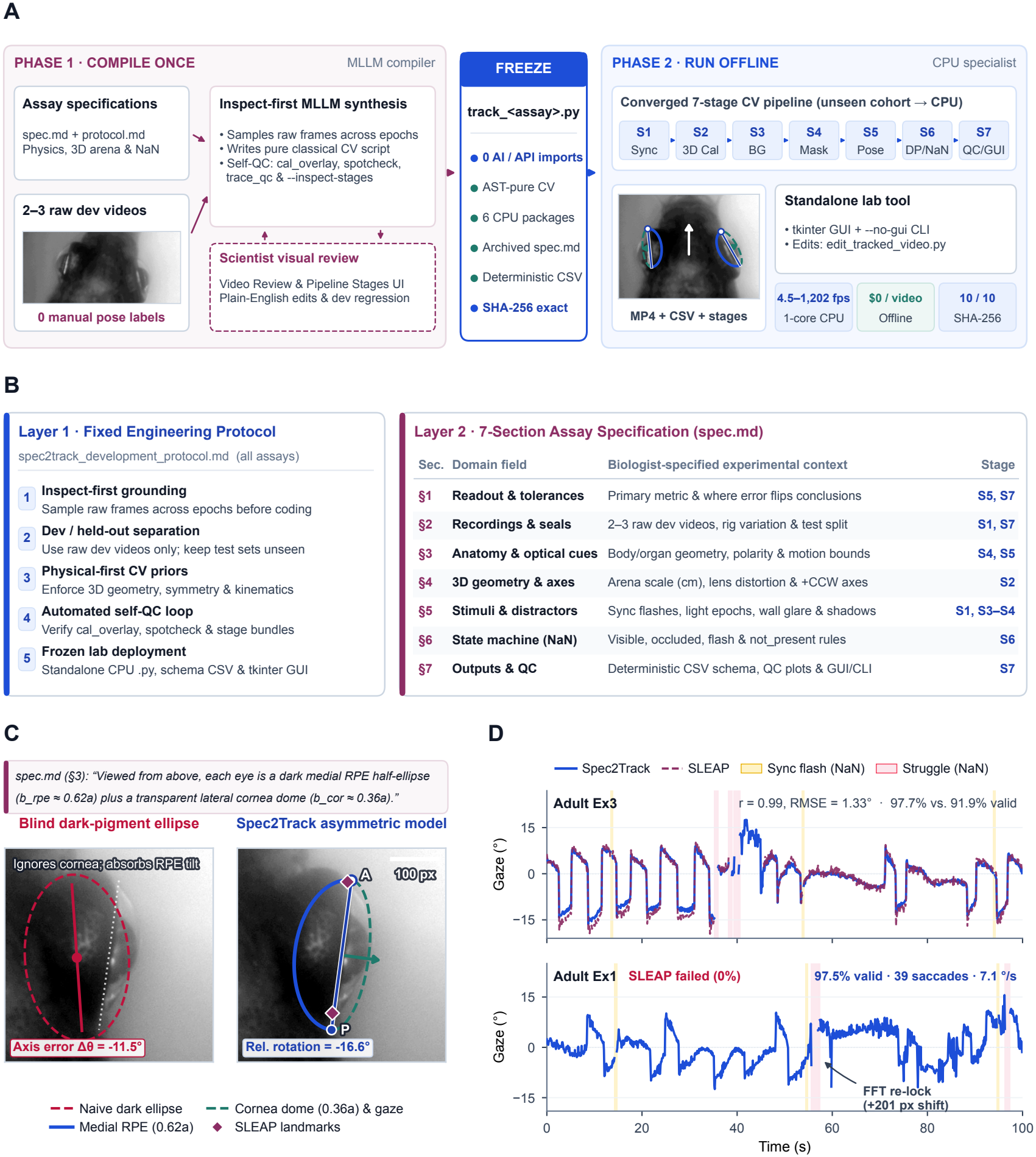
Spec2Track compiles natural-language experimental specifications into frozen, deterministic CPU trackers. **(A)** Two-phase compilation workflow. In *Phase 1*, an MLLM combines two-layer natural-language specifications (spec.md and spec2track_development_protocol.md) with 2–3 raw development videos (0 manual pose labels), inspects frames across epochs, synthesizes standalone classical vision code with self-QC overlays (_cal_overlay.png, _spotcheck.png, _trace_qc.png, --inspect-stages), and incorporates plain-English feedback from review_tracked_video.py. Frozen scripts (track_<assay>.py, verified by abstract syntax tree (AST) analysis with 0 AI/network imports, 6 CPU packages, and SHA-256 repeatability) execute offline in *Phase 2* across stages S1–S7 via an embedded tkinter GUI or --no-gui CLI (4.5–1,202 fps on 1 CPU core), with optional manual edits (edit_tracked_video.py). **(B)** Two-layer prompt architecture separating the fixed engineering protocol (*Layer 1*) from the 7-section assay specification (*Layer 2*, spec.md, §§1–7), describing experimental physics rather than specific tracking algorithms. **(C)** Adult zebrafish dorsal eye geometry (Example3, frame 351, right eye head-upright). *Left:* A blind dark-pigment ellipse fit (dashed rose) ignores the transparent cornea and tilts along dark pigment (Δ*θ* = −11.5° vs. true iris plane, dotted line). *Right:* Specifying the medial RPE (*b*_rpe_ ≈ 0.62*a*, blue) and lateral cornea dome (*b*_cor_ ≈ 0.36*a*, dashed teal) recovers the rotating A–P iris chord (−16.6°) and gaze vector, matching independent SLEAP landmarks (plum diamonds; scale bar, 100 px). **(D)** Adult zebrafish OKR concordance and rescue. *Top (Adult Ex3):* Spec2Track (blue) matches SLEAP (dashed plum; *r* = 0.99, bias-corrected RMSE = 1.33°, 97.7% vs. 91.9% non-flash coverage) while gating flashes (amber) and struggles (rose) as NaN. *Bottom (Adult Ex1):* Rescue where SLEAP failed (0%), recovering 97.5% valid coverage, 39 saccades, 7.1 °/s median slow-phase speed, and FFT re-locking across a +201 px head shift.

To guide synthesis without dictating implementations, Spec2Track separates universal software rules from assay-specific physics (Fig 1B). Layer 1, a fixed development protocol shared across all assays, enforces inspect-first frame grounding, strict isolation of held-out test videos, physical-first modeling of geometry and kinematics, self-QC verification, and standalone CPU packaging. Layer 2, a seven-section assay specification (spec.md), prompts the biologist to describe task readouts and error tolerances, development versus held-out recordings, anatomical and optical cues, 3D metric geometry and coordinate axes, stimuli and distractors, NaN-enforced occlusion or absence rules, and output formats. By design, all assay specifications describe experimental physics and biological goals without naming or prescribing specific computer-vision algorithms.

Dorsal video of the adult zebrafish optokinetic response (OKR) [30–32] illustrates how plain-English anatomical context resolves optical ambiguity (Fig 1C–D). Viewed from above, each eye consists of a dark medial retinal pigment epithelium (RPE) cup paired with a transparent lateral cornea dome. A naive dark-pigment ellipse fit ignores the transparent cornea and tilts medially along the pigmented rim, introducing an −11.5° orientation bias relative to the true iris plane (Fig 1C, left). Describing this asymmetric eye geometry in two sentences of spec.md recovers the rotating anterior–posterior iris chord (−16.6°) and outward gaze vector in close agreement with independently trained SLEAP landmarks (Fig 1C, right). On Adult Ex3, Spec2Track matches SLEAP conjugate eye angle (*r* = 0.99, bias-corrected RMSE = 1.33°, 97.7% vs. 91.9% non-flash valid coverage; Fig 1D, top) while masking all synchronization flashes and struggle bouts as NaN. On Adult Ex1, where SLEAP failed (0% tracked), Spec2Track automatically re-locked across a +201 px post-struggle head shift via Fourier-based registration, recovering 97.5% valid eye coverage, 39 OKR saccades, and a 7.1 °/s median slow-phase eye speed (Fig 1D, bottom).

### Cross-species generalization and convergence onto a unified seven-stage architecture

To test whether specification-driven compilation generalizes across preparations, we built 10 standalone trackers spanning three vertebrate species and diverse optical rigs (Fig 2A). Six mouse assays span wide-angle three-compartment H-Box foraging with wall occlusion, open-field spotlight exploration with specular wall glare, macro infrared head-fixed pupillometry with eyelid blinks [33–35], 3D vertical pole descent calibrated from a two-plane checkerboard [36], red-illuminated looming escape with a shelter and Perspex reflections [37–39], and two-animal mouse–cricket predation [40–44]. Beyond mice, the same workflow compiles a fat-tailed dunnart predation tracker [45], a 500 fps free-swimming larval zebrafish rheotaxis tracker resolving both eyes and a nine-point tail midline [46, 47], a dual-magnification (2×) head-fixed larval zebrafish OKR and tail tracker [30–32], and the free-yaw adult zebrafish OKR tracker. All 10 trackers compile without manual pose labels, execute offline on a single CPU core (4.5–1,202 fps), and produce byte-for-byte identical outputs across repeated runs (detailed quantitative validation follows in the next sections).

**Fig 2.**
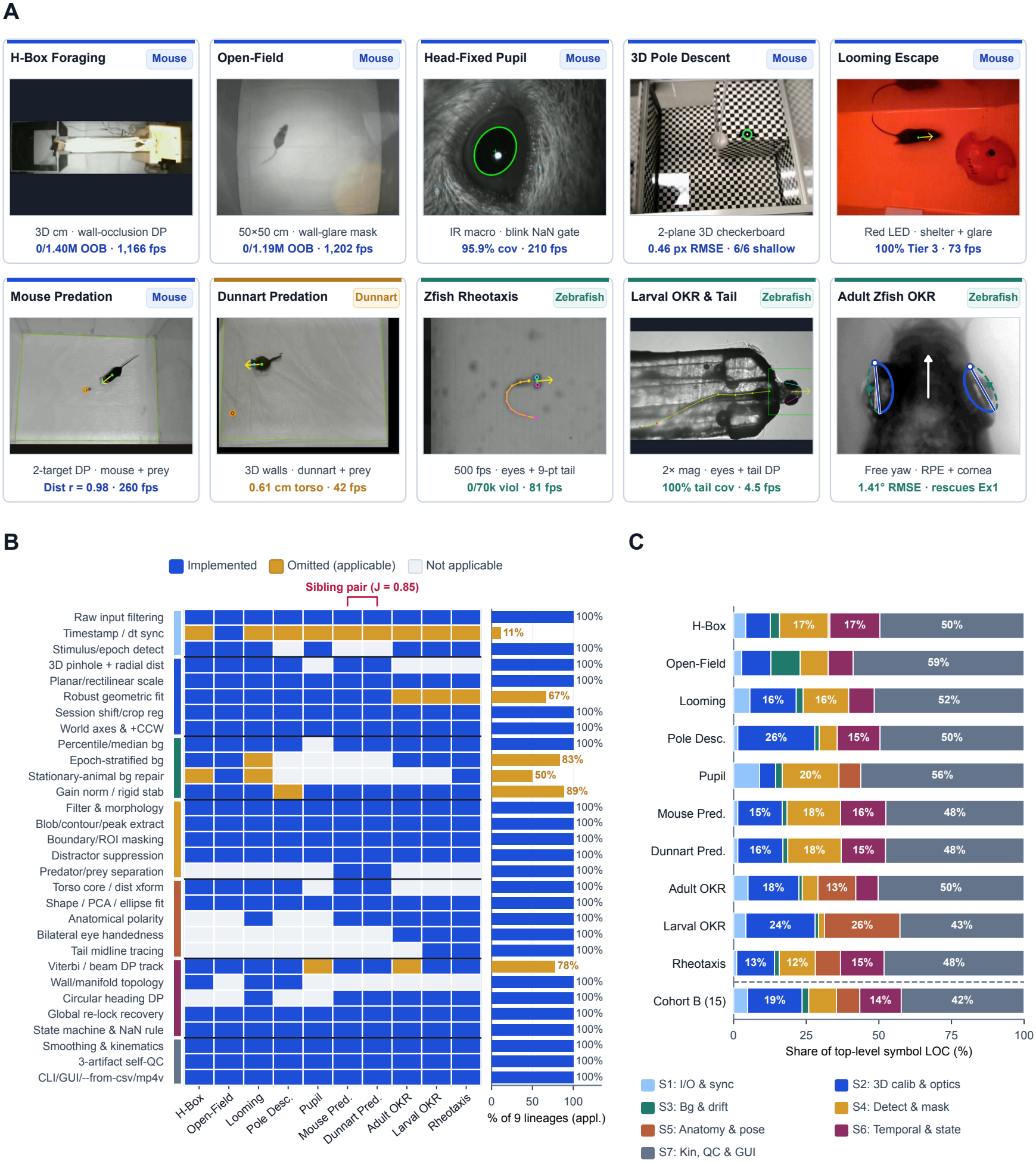
Spec2Track generalizes across 10 behavioral assays and 3 species while converging onto a unified 7-stage classical computer-vision architecture. **(A)** Representative tracked frames and performance profiles across all 10 compiled deterministic trackers spanning three vertebrate species (six mouse assays, top row and bottom-left; one fat-tailed dunnart predation assay; and three zebrafish assays covering 500 fps rheotaxis, dual-magnification larval OKR and tail tracking, and free-yaw adult OKR; 1.41° conjugate RMSE and Ex1 rescue vs. SLEAP). All scripts run locally on 1 CPU core (4.5–1,202 fps) with 0 manual pose annotations and produce SHA-256 byte-identical CSVs across repeats. **(B)** Cross-assay convergence across 30 abstract syntax tree (AST)-anchored functional operations (op01–op30) grouped across Pipeline Stages S1–S7 in all 10 canonical scripts (9 distinct lineages, disclosing the track_predation_mouse.py / track_predation_dunnart.py sibling pair at 0.8500 top-level symbol Jaccard vs. 0.2287 mean for non-sibling pairs; rose bracket). *Left heatmap:* blue marks runtime-active operations, ochre marks omitted applicable operations, and light gray marks assay-inapplicable operations. *Right bars:* adoption across the 9 distinct applicable lineages; 14/30 operations appear in 100% (9/9) of lineages, 3D pinhole calibration (op04) appears in 100% (5/5) of non-planar arenas, and two-animal predation extends the same core backbone via hierarchical predator masking (op17) and dual-target dynamic programming (op23). (C) Modular top-level symbol lines-of-code (LOC) allocation across the converged 7-stage pipeline (S1–S7, stage colors shared with Panel B) for all 10 canonical scripts and the Cohort B mean across 15 structured MLLM scripts (5 independent MLLMs × 3 assays). Static Python AST auditing across all 39 canonical and Cohort B scripts confirms 0 AI, deep-learning, or network imports.

Static AST analysis across all 39 trackers generated in this study—the 10 canonical scripts plus 29 additional scripts produced independently by five MLLMs in our cross-model benchmarks below—confirmed zero neural-network or network imports while mapping every top-level function and class to verified source-code lines. Because the mouse and dunnart predation trackers share a common codebase lineage (function- and class-name Jaccard overlap 0.85 vs. 0.23 mean across all other canonical pairs; rose bracket in Fig 2B), we quantified cross-assay convergence across the nine distinct canonical lineages. Without solver prescriptions in task prompts, compiled scripts converged onto a common seven-stage pipeline (S1–S7) encompassing 30 functional operations (Fig 2B). Fourteen operations—12 core vision modules spanning input filtering, coordinate calibration, morphological segmentation, distractor masking, orientation fitting, global re-locking, explicit NaN state logic, and kinematic smoothing, plus self-QC diagnostics and standalone GUI/CLI packaging—appeared in all 9/9 lineages. Assay-specific modules likewise reached 100% adoption wherever physically required, including percentile background modeling (8/8), stimulus detection (7/7), 3D pinhole and lens-distortion calibration (5/5 non-planar arenas), torso distance transforms (5/5), anatomical polarity and circular heading dynamic programming (5/5), wall or 3D surface topology (3/3), bilateral eye handedness (3/3), and tail-midline tracing (2/2). Two-animal predation extends this single-animal backbone cleanly by masking out the tracked predator before solving prey trajectories with an independent dynamic-programming pass.

Lines-of-code allocation across stages S1–S7 is consistent across the 10 canonical scripts and closely mirrored by the 15 structured trackers generated independently by five MLLMs across three assays (Fig 2C). Roughly half of each script (43%–59% in canonical scripts; 42% mean across the five-MLLM suite) implements the shared kinematic smoothing, self-QC, video rendering, and GUI/CLI shell (S7), while the remaining code shifts transparently with task physics—3D calibration expands to 26% in checkerboard-calibrated Pole Descent, and anatomical landmarking reaches 26% in Larval OKR & Tail. Across all 10 canonical scripts, MLLMs independently relied on the same compact classical toolkit (OpenCV video I/O, percentile backgrounding, Gaussian filtering, morphology, connected-component labeling, multiprocessing, and tkinter), demonstrating that compiled trackers follow an intelligible, auditable engineering structure rather than ad hoc code generation.

### Three-tier validation against supervised networks, foundation models, and blinded human raters

To evaluate tracking performance, we compared Spec2Track against supervised DeepLabCut/SLEAP networks, zero-shot foundation models, and blinded human raters across three tiers: full-session coverage and biological endpoints across all nine supervised-paired assays (Tier 1), absolute localization error against a blinded three-rater consensus and inter-rater noise floor [48] across 338 stratified frames (Tier 2), and blinded adjudication of 143 large-disagreement frames (Tier 3). Across 278 arena frames in Tier 2, Spec2Track maintained 100% coverage with mammalian torso RMSE of 0.57–0.91 cm, matching the non-author R2–R3 noise floor (0.56–0.78 cm; Fig 3A). Under standard likelihood filtering (*L* ≥ 0.6), DeepLabCut dropped 17%–20% of Open-Field and H-Box frames, reached 2.27 cm RMSE in Looming, and spiked to 9.59 cm on crickets (89% coverage vs. 2.33 cm at 100% coverage and 0.17 cm median for Spec2Track). Learned CNNs retained higher precision on unconstrained fine nose points (0.37 cm SuperAnimal and 0.63 cm DeepLabCut vs. 1.43 cm Spec2Track; S1 Fig), while excluding the investigator rater preserved all Spec2Track torso margins (0.40–0.86 cm RMSE; S2 Fig). On head-fixed pupillometry (60 frames; Fig 3B), filtered DeepLabCut recovered only 35% of visible pupils and unfiltered coordinates inflated RMSE to 34.2 px (9.1% blink recall), whereas Spec2Track achieved 4.3 px RMSE (1.9 px median, matching the 1.9 px human floor) with 94% visible recall and 92% visibility accuracy.

**Fig 3.**
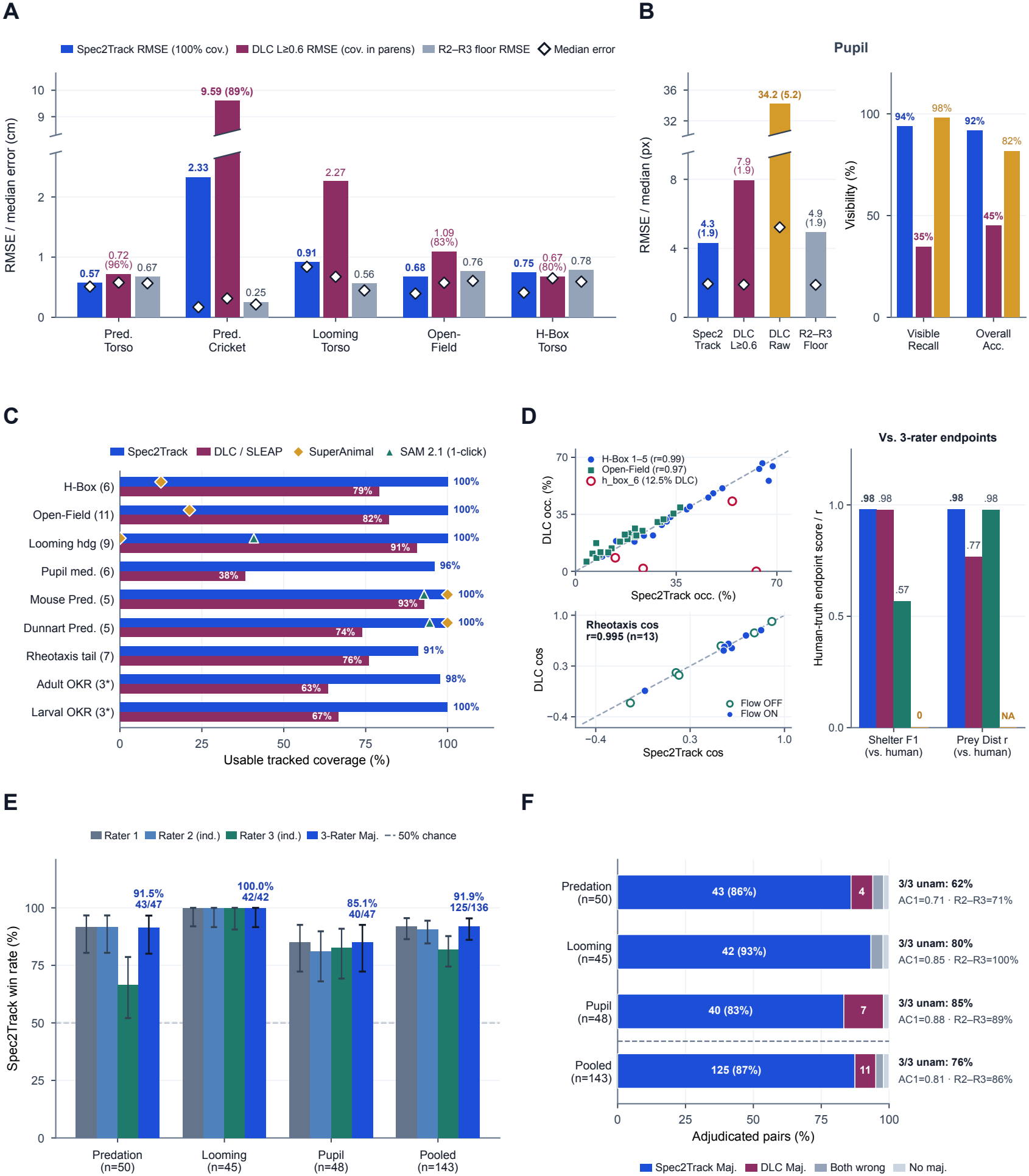
Three-tier validation against blinded human truth, full-session baselines, and contested disagreements. **(A)** Tier 2 localization error (RMSE bars; diamonds, medians) against 3-rater consensus across 278 arena frames alongside the independent R2–R3 noise floor (slate; broken Y-axis shows 9.59 cm DLC cricket RMSE). Spec2Track maintains 100% coverage (0.57–0.91 cm mammal torso RMSE). **(B)** Tier 2 mouse pupil diameter error (*left*, px, *n* = 60, 49 visible) and visibility classification (*right*, %): Spec2Track achieves 4.3 px RMSE (1.9 px median matching the R2–R3 floor), 94% visible recall, and 92% visibility accuracy vs. 35% recall for DLC *L* ≥ 0.6 and 34.2 px RMSE for DLC Raw. **(C)** Full-session usable coverage across all 9 DLC/SLEAP-paired assays overlaid with SuperAnimal (*L* ≥ 0.1, diamonds) and 1-click SAM 2.1 (triangles); asterisks mark OKR cohorts including 0%-tracked baseline rescues. **(D)** Biological endpoint concordance vs. DLC (*left:* H-Box occupancy, *r* = 0.99 excluding h_box_6; Open-Field spotlight, *r* = 0.97; rheotaxis upstream_cos, *r* = 0.995) and vs. 3-rater consensus (*right:* Looming shelter F1; Predation distance *r*). **(E–F)** Blinded Tier 3 A/B adjudication across 143 disagreement pairs showing win rates with 95% Wilson CIs (**E**; pooled 91.9%, 125/136; R2–R3 agreed 91.7%, 100/109) and agreement breakdowns (**F**; 75.5% unanimous, Gwet’s AC1 = 0.81).

Across full sessions in Tier 1, Spec2Track maintained 91%–100% usable coverage across all nine supervised-paired assays versus 38%–93% for DeepLabCut/SLEAP, matching SLEAP across a 1.76× magnification shift on Adult Ex2 (*r* = 0.98, RMSE = 1.50°) and rescuing 0%-tracked adult and larval OKR recordings (Fig 3C; S3 Fig). Evaluated zero-shot on the same calibrated geometry, SuperAnimal-TopViewMouse (*L* ≥ 0.1) achieved 100% coverage in white predation arenas but fell to 21% in Open-Field, 13% in H-Box, and 0% under red-LED Looming (85% after grayscale conversion, still missing sheltered frames; S1 Fig), while single-click Meta SAM 2.1 lost the mouse after shelter occlusion in 7/9 Looming sessions (41% mean coverage). Downstream biological endpoints agreed closely between Spec2Track and DeepLabCut—H-Box occupancy (*r* = 0.99, excluding the 12.5%-coverage h_box_6 outlier), Open-Field spotlight occupancy (*r* = 0.97), and larval rheotaxis alignment (*r* = 0.995; Fig 3D, left; S2 Fig)—while human-consensus scoring confirmed top Looming shelter classification (F1 = 0.98) and predator–prey distance (*r* = 0.98 vs. 0.77 for DeepLabCut; Fig 3D, right). On 3D Pole Descent (no supervised baseline), checkerboard reprojection achieved 0.46 px median error with 6/6 mice landing in the shallow quadrant (S3 Fig).

In Tier 3, three blinded raters adjudicated 143 randomized, identically styled disagreement pairs across Predation (*n* = 50), Looming (*n* = 45), and Pupil (*n* = 48) (Fig 3E–F). Spec2Track won for every individual rater (82.0%–92.1%) and by three-rater majority in every assay—91.5% in Predation (43/47), 100.0% in Looming (42/42), and 85.1% in Pupil (40/47)—giving a pooled majority win rate of 91.9% (125/136; 95% Wilson CI 86.1%–95.4%, exact binomial *p* = 1.22 × 10^−25^). Inter-rater agreement was high (75.5% unanimous, Gwet’s AC1 = 0.81 [49]), and restricting to pairs where both independent non-author raters agreed yielded an identical 91.7% win rate (100/109, *p* = 1.44 × 10^−20^; S2 Fig). Together, these three tiers show that Spec2Track matches the human inter-rater floor on body and pupil tracking, preserves full-session coverage where supervised and foundation models drop out, and wins over 90% of contested disagreements without manual pose labels.

### Physical calibration and contextual constraints eliminate impossible neural tracking errors

Even high-confidence neural detections routinely violate arena geometry and optics because local detectors lack a calibrated model of walls, reflections, and occlusions. In wide-angle H-Box recordings (1.40M active frames across six sessions), Spec2Track projects the 35 cm top rim and 0 cm floor perimeter through a 3D pinhole and lens-distortion model to map perspective wall overhangs (Fig 4A). Without this geometry, confident DeepLabCut detections (*L* ≥ 0.6) placed 4.71% (51,606) of valid frames onto wall overhangs or reflections and snapped 327 confident frames (plus 88,586 unfiltered frames, 6.32%) more than 1.5 cm outside the arena—including *L* = 1.00 detections 11.0 cm beyond the wall—versus 0 exterior detections for Spec2Track. In red-illuminated Looming assays, DeepLabCut (*L* ≥ 0.6), SuperAnimal, and SAM 2.1 all dropped out during shelter occlusion, while DeepLabCut snapped with *L* = 0.97 onto a Perspex wall reflection 5.2 cm outside the arena as Spec2Track remained locked on the mouse (Fig 4B). Across 2.62M target-frames (36 sessions), Spec2Track recorded 0 out-of-arena localizations versus 99,907 (3.82%) for unfiltered DeepLabCut and 1,657 (0.08%, up to 6.38% in Looming) at *L* ≥ 0.6 (Fig 4C).

**Fig 4.**
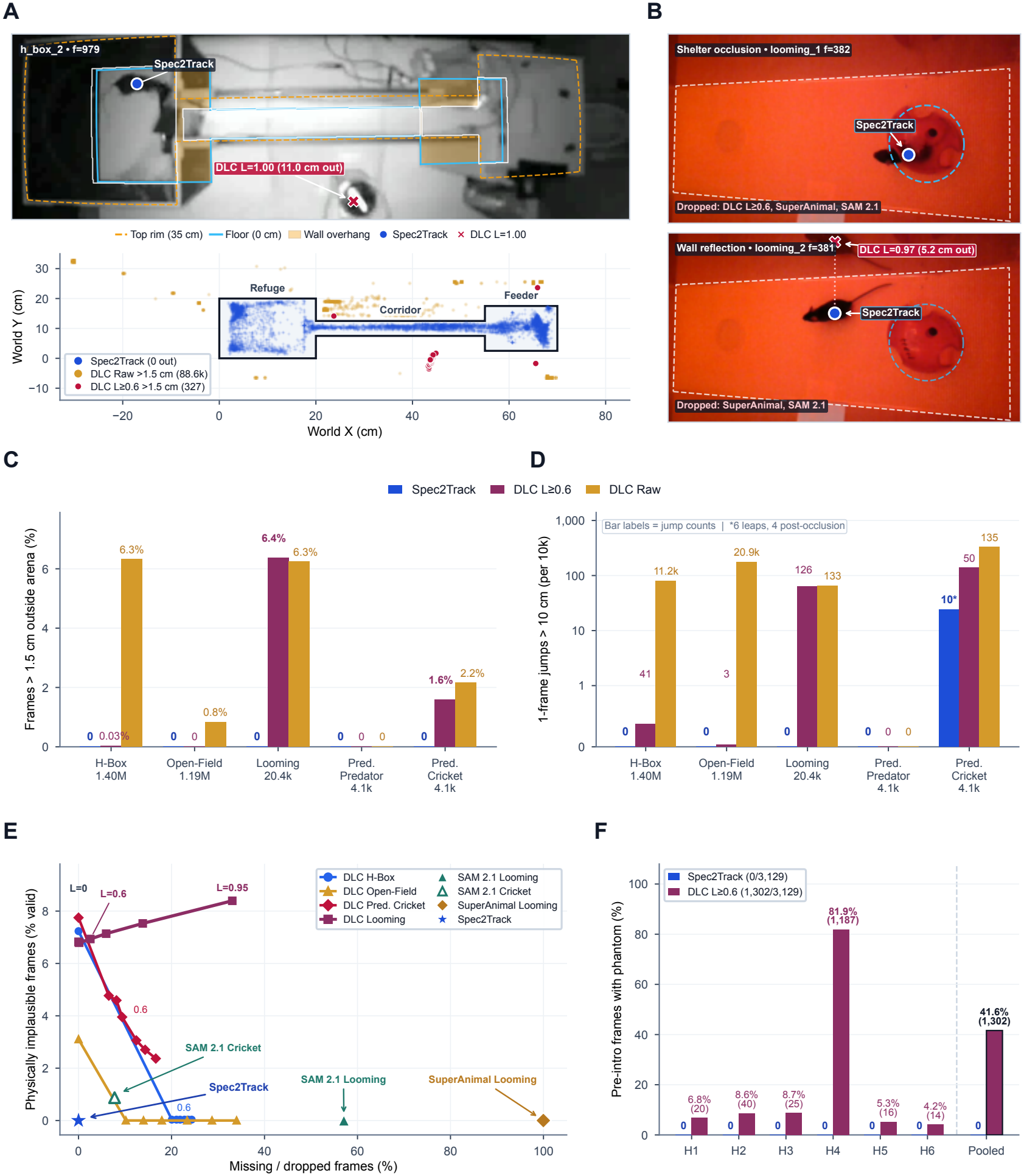
Physical calibration and contextual constraints eliminate impossible neural tracking errors across 2.62 million frames. **(A)** 3D calibration in wide-angle H-Box (h_box_2, frame 979; *top*) and calibrated world coordinates across six sessions (1.40M frames; *bottom*), mapping 35 cm top rim (ochre), 0 cm floor (cyan), and perspective wall overhangs (amber). DLC (*L* ≥ 0.6) places 4.71% of valid detections on overhangs/reflections and 327 frames outside the floor (plus 88,586 DLC Raw) vs. 0 for Spec2Track. **(B)** Looming failures under shelter occlusion (*top*) and Perspex wall reflection (*bottom*): neural baselines drop out or snap onto wall glare (*L* = 0.97, 5.2 cm outside) while Spec2Track stays locked. **(C)** Out-of-arena detections (> 1.5 cm outside bounds, % valid) across 2.62M target-frames: 0 for Spec2Track vs. 99,907 (DLC Raw) and 1,657 (DLC *L* ≥ 0.6). **(D)** Single-frame non-stutter jumps (> 10 cm per 10k transitions, symlog): 0 across 2.61M mammal frames and 10 DLC-confirmed cricket displacements (asterisk) for Spec2Track vs. 32,341 raw and 220 confident DLC teleports. **(E)** Missing-frame vs. physical-violation Pareto frontier across DLC thresholds (*L* = 0.0–0.95), SAM 2.1, and SuperAnimal; Spec2Track occupies (0%, 0%) on mammal assays. **(F)** Phantom mouse detections across 3,129 empty pre-introduction H-Box frames (H1–H6): 41.6% for DLC *L* ≥ 0.6 (81.9% in H4) vs. 0% for Spec2Track.

Calibrated arena topology and continuous trajectory modeling likewise eliminated non-physical single-frame jumps (> 10 cm across normal transitions; Fig 4D). Across 2.61M mammal frames, Spec2Track incurred 0 teleports versus 32,341 in unfiltered DeepLabCut (including 1,522 single-frame through-wall jumps in H-Box) and 220 at *L* ≥ 0.6 (up to 43.6 cm). On predation crickets, Spec2Track registered only 10 displacements above 10 cm (10.1–16.3 cm), all independently confirmed by DeepLabCut as genuine escape leaps (6/6) or post-contact re-acquisitions (4/4). Confidence thresholding cannot eliminate these errors without steep data loss (Fig 4E): sweeping DeepLabCut from *L* = 0.0 to 0.95 drove heavy dropout in H-Box (24.3%), Open-Field (34.0%), and crickets (16.6%), while on Looming stricter filtering actively worsened violations from 6.82% to 8.39% (33.1% missing) because wall reflections scored higher confidence than the mouse. Zero-shot foundation models hit similar ceilings (99.98% missing raw-RGB Looming for SuperAnimal; 57.1% missing after shelter occlusion for SAM 2.1), whereas Spec2Track occupied (0% missing, 0% violations) on mammal assays and replicated this separation in 500 fps larval zebrafish rheotaxis (0 violations at 90.9% tail coverage vs. 130.3 violations/10k at 39.3% coverage for DeepLabCut *L* ≥ 0.95; S2 Fig).

Finally, because local detectors always output a maximum-likelihood coordinate even in an empty arena, DeepLabCut (*L* ≥ 0.6) hallucinated a mouse on 41.6% (1,302/3,129) of pre-introduction H-Box frames—peaking at 81.9% in session H4—and SuperAnimal emitted 3.3% empty-arena phantoms, whereas Spec2Track’s background and entry gating recorded 0/3,129 (Fig 4F; S1 Fig). Supplying DeepLabCut (*L* ≥ 0.6) with Spec2Track’s calibrated arena bounds (> 1.5 cm rejection), 5-frame median filtering, and ≤ 5-frame interior linear interpolation eliminated out-of-arena snaps by construction (1,657 to 0), cut teleports (220 to 30), and improved Tier 2 Looming localization (2.27 to 0.79 cm torso RMSE) by stripping exterior wall reflections, while raising Looming dropout (2.54% to 4.70%; S2 Table). However, post-processing left multi-frame coverage loss (18.15% pooled spatial missingness), empty-arena H-Box phantoms (42.4%), in-bounds cricket distractor locks (9.35 cm RMSE), and right-eye Pupil collapse (16.9% median coverage) unresolved. Applying the same filter to unfiltered DLC Raw recovered coverage (3.15% missing) only at the cost of 5,758 residual teleports, 7.12–9.11 cm Tier 2 RMSEs, and 0% Pupil blink recall (S2 Table). Together, these multi-million-frame audits show that encoding experimental geometry, optics, and presence rules directly into compiled trackers eliminates out-of-bounds snaps, through-wall teleports, and empty-arena hallucinations without sacrificing coverage.

### Structured specifications, visual feedback, and cross-model generalization drive compilation accuracy

To separate the effects of upfront structured specifications from iterative visual feedback, we ran a controlled ablation across three species—Mouse H-Box, Dunnart Predation, and 500 fps Larval Zebrafish Rheotaxis— comparing minimal prompts against Spec2Track’s structured two-layer prompts under the same MLLM (Gemini 4) and Turn 0 to Turn 1 review loop. Across 12 frozen scripts on eight strictly held-out recordings (921,015 frames; Fig 5A–B), the two inputs solved distinct failure classes. Minimal prompts failed all six protocol and self-QC deliverables (0/6 vs. 6/6 structured), overfitted development cameras on shifted H-Box mice after feedback (95th-percentile error worsening from 5.3 to 15.8 cm), inverted vertical coordinates in Dunnart Predation (15.8–31.0 cm raw error vs. 0.41–0.77 cm after Y-inversion), and produced mirrored zebrafish headings (117°–129°) with 0% dorsal eye handedness. Structured specifications resolved world axes, 3D shift resilience, 100% eye handedness, and packaging at Turn 0, while one turn of visual review refined optical and postural edge cases—cutting H-Box 95th-percentile error to 7.7 cm, Dunnart torso/nose error to 1.10/0.68 cm, and zebrafish heading error from 4.6° to 2.9°.

**Fig 5.**
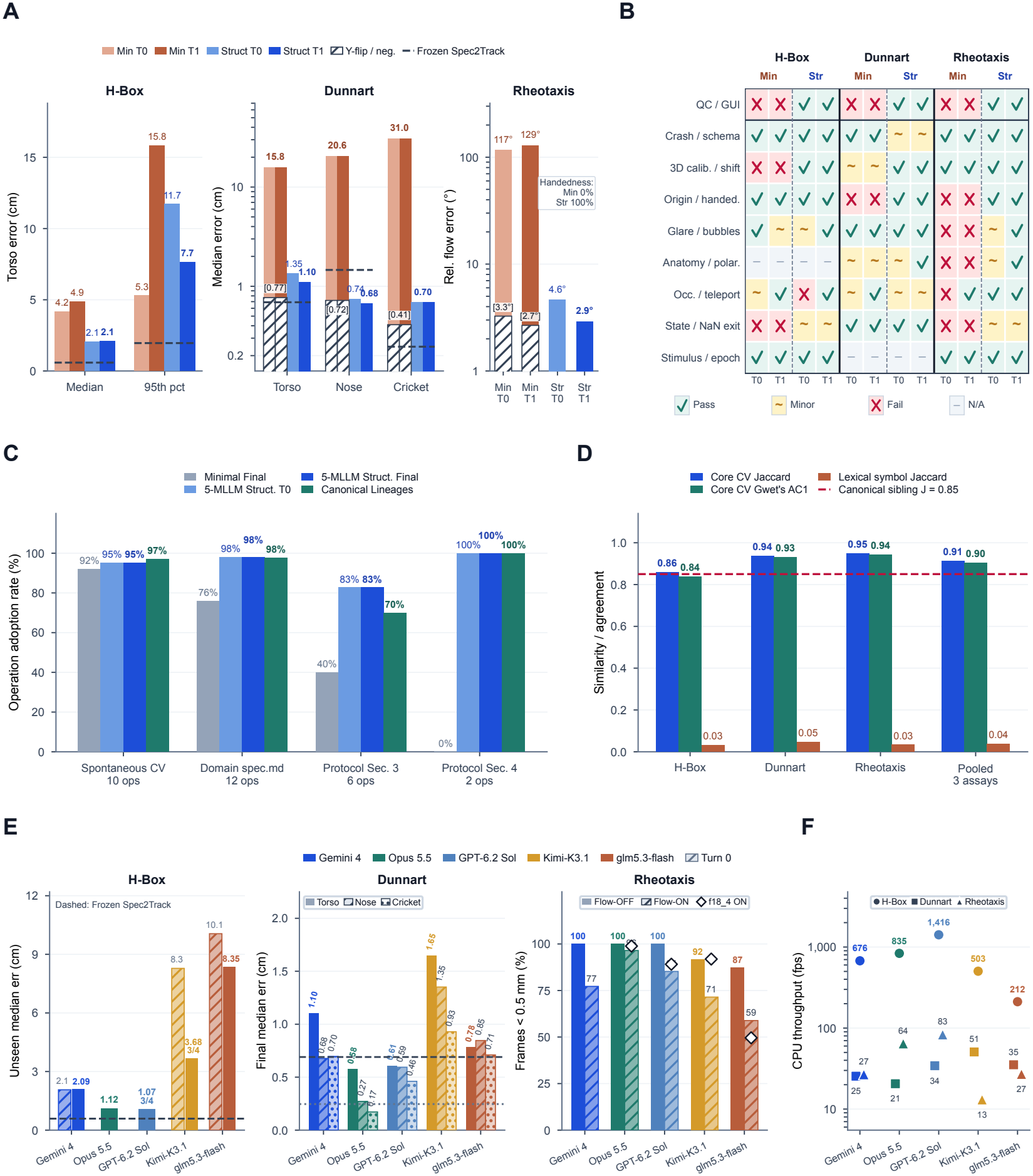
Controlled ablation, prompt attribution, functional convergence, and cross-MLLM generalization. **(A)** Held-out errors from the 3-species × 2-arm × 2-turn sandbox ablation (12 scripts, 8 held-out videos, 921,015 frames) comparing minimal (Min) vs. structured (Str) prompts at Turn 0 (T0) and Turn 1 (T1); dashed lines mark frozen Spec2Track. *Left (H-Box unseen):* feedback worsens Min 95th-percentile error (5.3 to 15.8 cm) while Str drops from 11.7 to 7.7 cm. *Middle (Dunnart):* Min inverts the vertical axis (15.8–31.0 cm raw vs. hatched Y-flipped diagnostic), whereas Str resolves world coordinates at Turn 0. *Right (Rheotaxis f18_4):* Min mirrors headings (117°–129°; 0% eye handedness) vs. 100% handedness and 2.9° error for Str. **(B)** Protocol/QC compliance (0/6 Min vs. 6/6 Str) and 8-category held-out failure taxonomy across all 12 scripts. **(C)** Operation adoption by prompt provenance across 30 AST-verified operations for Minimal (*N* = 3), 5-MLLM structured T0/Final (*N* = 15), and canonical lineages (*N* = 9). **(D)** Cross-MLLM functional convergence across five models and three assays (28 core CV ops): pairwise Jaccard (0.86–0.95; pooled 0.91) and Gwet’s AC1 (pooled 0.90) exceed the canonical sibling pair (*J* = 0.85, dashed) despite 0.04 lexical symbol overlap. **(E)** Held-out accuracy across five MLLMs on H-Box (Turn 0 hatched vs. final solid; 3/4, one failed session), Dunnart Predation (final torso/nose/cricket medians), and Rheotaxis head precision (< 0.5 mm Flow-OFF/Flow-ON; diamonds, f18_4; Gemini 4 evaluated on f18_4). **(F)** Single-core Apple M4 Max CPU throughput (13–1,416 fps, log scale) across all 15 final MLLM × assay scripts.

To test whether specification-driven compilation generalizes across language models, we prompted five independent MLLMs spanning commercial, open-weight, and lightweight tiers (Gemini 4, Opus 5.5, GPT-6.2 Sol, Kimi-K3.1, and glm5.3-flash) identically in isolated sandboxes across the same three assays (15 structured trackers). Attributing all 30 AST-verified operations by prompt source showed that MLLMs supplied core vision routines spontaneously (92% minimal vs. 95% structured), whereas spec.md raised adoption of world-coordinate, handedness, and topology constraints from 76% to 98%, protocol safeguards from 40% to 83%, and packaging rules drove QC/GUI compliance from 0% to 100% (Fig 5C). Across the 28 core vision operations, the five MLLMs converged onto the same functional pipeline (pairwise Jaccard 0.86–0.95, pooled 0.91; Gwet’s AC1 = 0.90; Fig 5D).

On the held-out cohorts, all 15 cross-MLLM trackers achieved 0 out-of-arena detections and 100% zebrafish dorsal eye handedness, with accuracy scaling cleanly with model capacity (Fig 5E; S4 Fig). The three general-purpose commercial models (Gemini 4, Opus 5.5, and GPT-6.2 Sol) generalized most reliably, achieving 1.07–2.09 cm H-Box error (4/4 sessions for Gemini 4 and Opus 5.5; 3/4 for GPT-6.2 Sol), 0.17–1.10 cm Dunnart error, and 77.2%–96.5% Flow-ON rheotaxis precision within 0.5 mm, with Opus 5.5 converging at Turn 0 across all three assays. Open-weight Kimi-K3.1 improved sharply with visual feedback on H-Box (8.3 to 3.68 cm, 3/4 sessions; 71.5% Flow-ON), whereas lightweight glm5.3-flash tracked planar Dunnart predation (0.78 cm torso) but struggled on 3D H-Box (8.35 cm, 325 teleports) after leaving a planar transform active during inference. Adding non-prescriptive protocol safeguards eliminated Kimi-K3.1’s hardcoded registration template (2.49 cm across 4/4 H-Box sessions) and glm5.3-flash’s 2D/3D mismatch (325 to 5 teleports, 0 cross-wall jumps), while confirming that safeguards alone cannot substitute for visual-geometric capacity on demanding 3D or 500 fps assays (S4 Fig). All 15 scripts ran offline on one CPU core at 13– 1,416 fps (Fig 5F). Together, these experiments show that pairing explicit experimental physics with brief visual review reproducibly compiles fast, accurate CPU trackers across independent general-purpose MLLMs, while lightweight models remain limited on complex 3D and 500 Hz assays.

### Cross-rig resilience, single-core CPU speed, bit-identical reproducibility, and zero marginal runtime cost

Camera shifts and illumination changes routinely break neural trackers, forcing repeated retraining: across our nine supervised-paired assays, collaborators relied on 14 previously trained DeepLabCut or SLEAP models (2,960–3,320+ labeled frames, ∼26–32 h of manual labeling, and ∼46–48 h of GPU training across the seven logged assays; Table 1, S1 Table). On the six-session Mouse Pupil cohort (497,004 frames), a shared DeepLabCut model trained on both eyes still dropped from 87.4% median coverage on left eyes to 11.2% on right eyes, whereas Spec2Track held 96.7% and 95.1% without retraining (Fig 6A, left). Across six top-view mouse and dunnart rig conditions, zero-shot SuperAnimal-TopViewMouse (*L* ≥ 0.1) matched clean white predation arenas (100%) and grayscale-converted Looming (84.7%), but fell to 21.2% in Open-Field, 12.5% in H-Box, and 0% under red-LED Looming, while Spec2Track sustained 100% across all six (Fig 6A, right).

**Fig 6.**
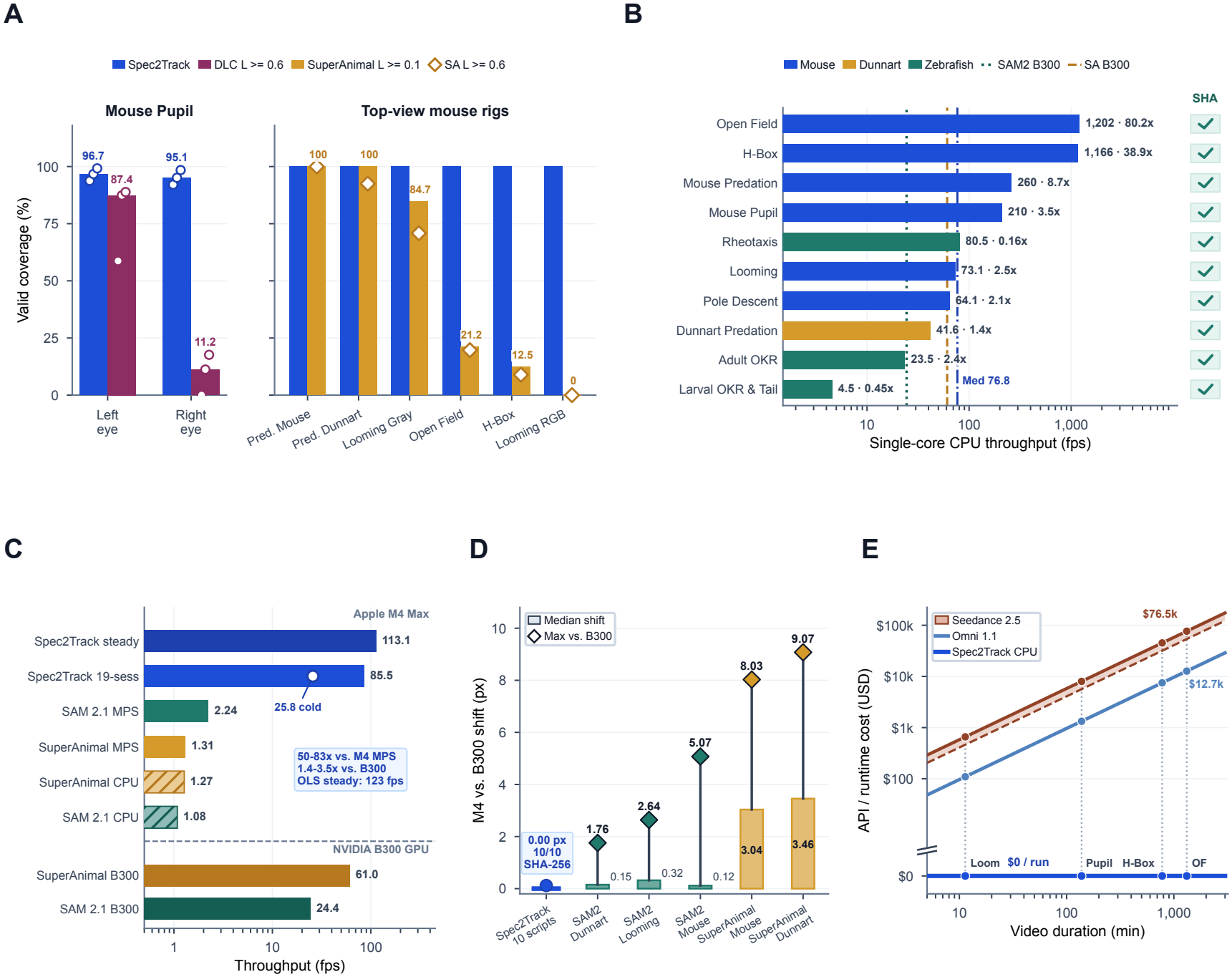
Cross-rig generalization, offline single-core CPU speed, hardware parity, determinism, and cost scaling. **(A)** Valid coverage (%): *Left (Mouse Pupil, 497,004 frames):* shared DLC model (*L* ≥ 0.6) drops from 87.4% (left eye) to 11.2% (right eye), whereas Spec2Track holds 96.7% and 95.1% (dots, sessions; bars, medians). *Right (Top-view mouse rigs, 346 frames):* SuperAnimal (*L* ≥ 0.1 bars; *L* ≥ 0.6 diamonds) drops on Open-Field (21.2%), H-Box (12.5%), and red-LED Looming (0%) vs. 100% for Spec2Track. **(B)** Single-core Apple M4 Max CPU speed (--workers 1 --no-video, log scale) and 2-run SHA-256 determinism (green checks, 10/10 exact across 415,157 frames/pass) vs. NVIDIA B300 SAM 2.1 (24.4 fps, dotted) and SuperAnimal (61.0 fps, dashed). **(C)** Apple M4 Max hardware parity (182 clip frames) and 19-session Looming + Predation speed (27,164 frames) vs. NVIDIA B300: Spec2Track reaches 113.1 fps post-calibration steady state (123.5 fps across all 19 sessions), 85.5 fps end-to-end across all 19 sessions, and 25.8 fps cold on 2 s clips (circle). **(D)** Cross-hardware shift (Apple M4 Max vs. NVIDIA B300, px): 0.00 px across 10/10 Spec2Track scripts vs. up to 5.07 px for SAM 2.1 and 9.07 px for SuperAnimal. **(E)** Marginal runtime cost vs. video duration (log–log scale) comparing offline Spec2Track ($0/run) against published video in-context learning rates [27] (Omni 1.1 $9.64/min; Seedance 2.5 $40.82–$58.06/min; Open-Field 1,318 min: $0 vs. $12.7k–$76.5k).

**Table 1.**
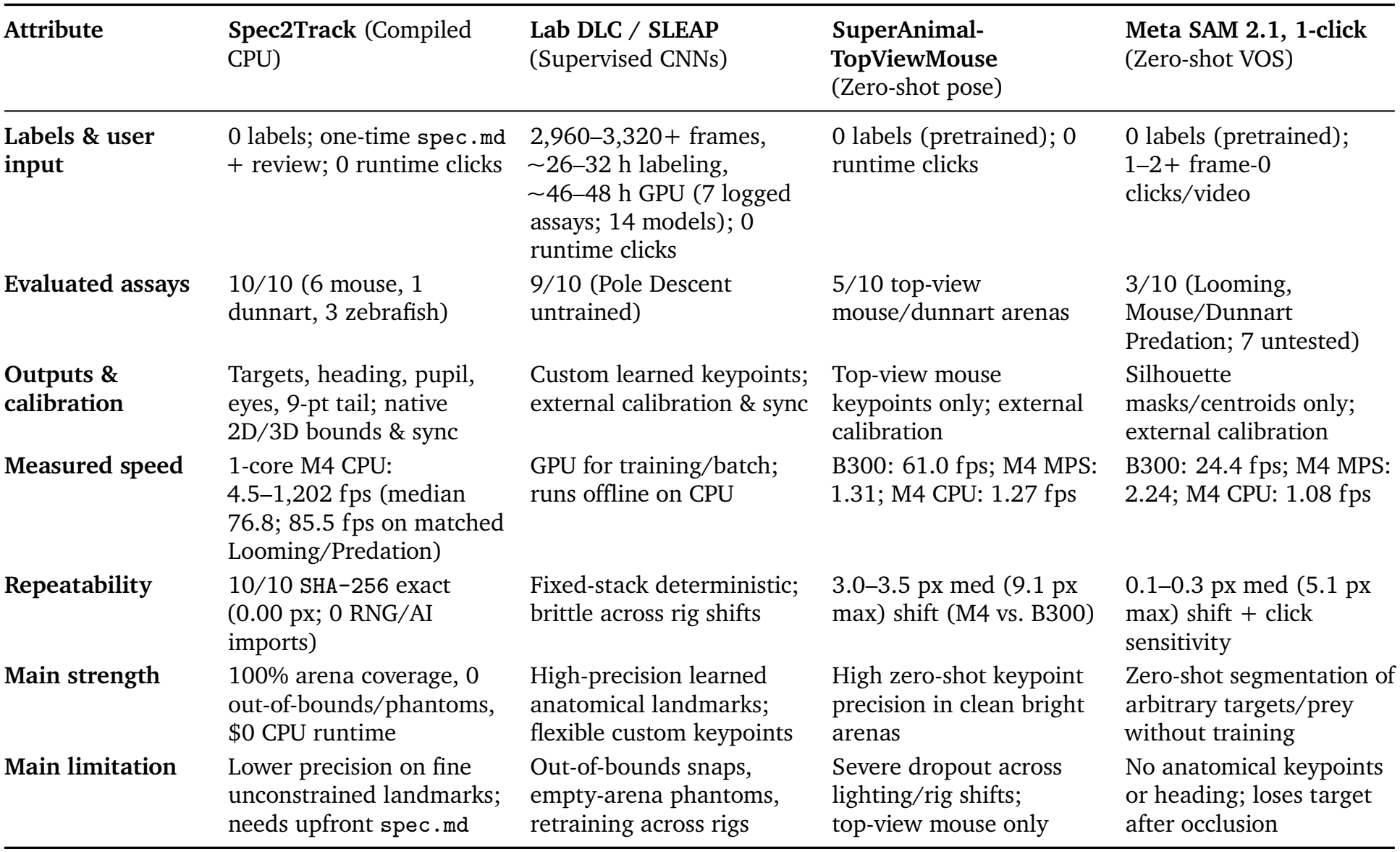
Empirical comparison of behavioral tracking paradigms across measured cohorts, effort, speed, repeatability, and scope.

| **Attribute** | **Spec2Track** (Compiled CPU) | **Lab DLC / SLEAP** (Supervised CNNs) | **SuperAnimal-TopViewMouse** (Zero-shot pose) | **Meta SAM 2.1, 1-click** (Zero-shot VOS) |
|---|---|---|---|---|
| **Labels & user input** | 0 labels; one-time spec.md + review; 0 runtime clicks | 2,960–3,320+ frames, ~26–32 h labeling, ~46–48 h GPU (7 logged assays; 14 models); 0 runtime clicks | 0 labels (pretrained); 0 runtime clicks | 0 labels (pretrained); 1–2+ frame-0 clicks/video |
| **Evaluated assays** | 10/10 (6 mouse, 1 dunnart, 3 zebrafish) | 9/10 (Pole Descent untrained) | 5/10 top-view mouse/dunnart arenas | 3/10 (Looming, Mouse/Dunnart Predation; 7 untested) |
| **Outputs & calibration** | Targets, heading, pupil, eyes, 9-pt tail; native 2D/3D bounds & sync | Custom learned keypoints; external calibration & sync | Top-view mouse keypoints only; external calibration | Silhouette masks/centroids only; external calibration |
| **Measured speed** | 1-core M4 CPU: 4.5–1,202 fps (median 76.8; 85.5 fps on matched Looming/Predation) | GPU for training/batch; runs offline on CPU | B300: 61.0 fps; M4 MPS: 1.31; M4 CPU: 1.27 fps | B300: 24.4 fps; M4 MPS: 2.24; M4 CPU: 1.08 fps |
| **Repeatability** | 10/10 SHA-256 exact (0.00 px; 0 RNG/AI imports) | Fixed-stack deterministic; brittle across rig shifts | 3.0–3.5 px med (9.1 px max) shift (M4 vs. B300) | 0.1–0.3 px med (5.1 px max) shift + click sensitivity |
| **Main strength** | 100% arena coverage, 0 out-of-bounds/phantoms, \$0 CPU runtime | High-precision learned anatomical landmarks; flexible custom keypoints | High zero-shot keypoint precision in clean bright arenas | Zero-shot segmentation of arbitrary targets/prey without training |
| **Main limitation** | Lower precision on fine unconstrained landmarks; needs upfront spec.md | Out-of-bounds snaps, empty-arena phantoms, retraining across rigs | Severe dropout across lighting/rig shifts; top-view mouse only | No anatomical keypoints or heading; loses target after occlusion |

Compiled classical trackers also run rapidly on a single laptop CPU core (Fig 6B–C). Across all 10 frozen scripts (415,157 frames per pass on one Apple M4 Max core), single-core throughput spanned 4.5–1,202 fps (median 76.8 fps, up to 80.2× real time), outperforming NVIDIA B300 GPU inference for Meta SAM 2.1 (24.4 fps) on 8/10 assays and SuperAnimal (61.0 fps) on 7/10 assays (Fig 6B). In controlled same-machine tests on Looming and Predation (Fig 6C), single-core Spec2Track reached 113.1 fps post-calibration steady state (123.5 fps across all 19 sessions)—50×–83× faster than local M4 Max GPU inference (1.31–2.24 fps) and 87×–104× faster than local CPU PyTorch (1.08–1.27 fps)—averaging 85.5 fps end-to-end across all 19 sessions (1.4×–3.5× faster than both models on a B300) and 25.8 fps even on cold 2 s clips.

Because frozen scripts contain no neural-network, network, or random-number calls, all 10/10 produced byte-for-byte identical SHA-256 CSVs across repeated offline passes (0.00 px shift; Fig 6B,D). By contrast, running the same clips on Apple M4 Max versus NVIDIA B300 introduced floating-point coordinate drift up to 5.07 px for SAM 2.1 and 3.04–3.46 px median (9.07 px max) for SuperAnimal (Fig 6D). Offline CPU execution scales at $0 marginal cost after a one-time Phase 1 compilation (typically a few dollars of MLLM API tokens per assay); by contrast, while locally executed GPU trackers also avoid per-minute fees, applying published API rates for generative video in-context learners [27] to our Open-Field cohort (1,318 min) would cost $12.7k (Omni 1.1) to $76.5k (Seedance 2.5) for a single pass (Fig 6E). Together, these benchmarks (summarized across paradigms in Table 1) show that compiled Spec2Track trackers deliver fast laptop execution, exact repeatability, and zero marginal runtime cost across shifting laboratory rigs.

### Zero-code desktop workflow, stage-by-stage visual auditing, and non-destructive trajectory editing

To make compiled trackers usable in experimental laboratories without programming, each frozen Spec2Track script bundles a cross-platform desktop interface alongside a headless batch command-line mode (Fig 7A). Launching any tracker without arguments opens a file-queue GUI supporting output routing, multi-core worker selection, calibration-only checks, --from-csv video re-rendering, and optional stage export, while --no-gui runs the identical deterministic core in scripted batch pipelines. For quality control, the companion reviewer (review_tracked_video.py) automatically recognizes each assay’s column schema and displays tracked video alongside synchronized rectified arena maps, live behavioral telemetry, and event jumpers for high-interest episodes such as close approaches, occlusions, or captures (Fig 7B). Experimentalists flag questionable intervals with a single keystroke and export timestamped feedback reports (<stem>_feedback.md) and contact sheets to drive Phase 1 refinement or document cohort audits.

**Fig 7.**
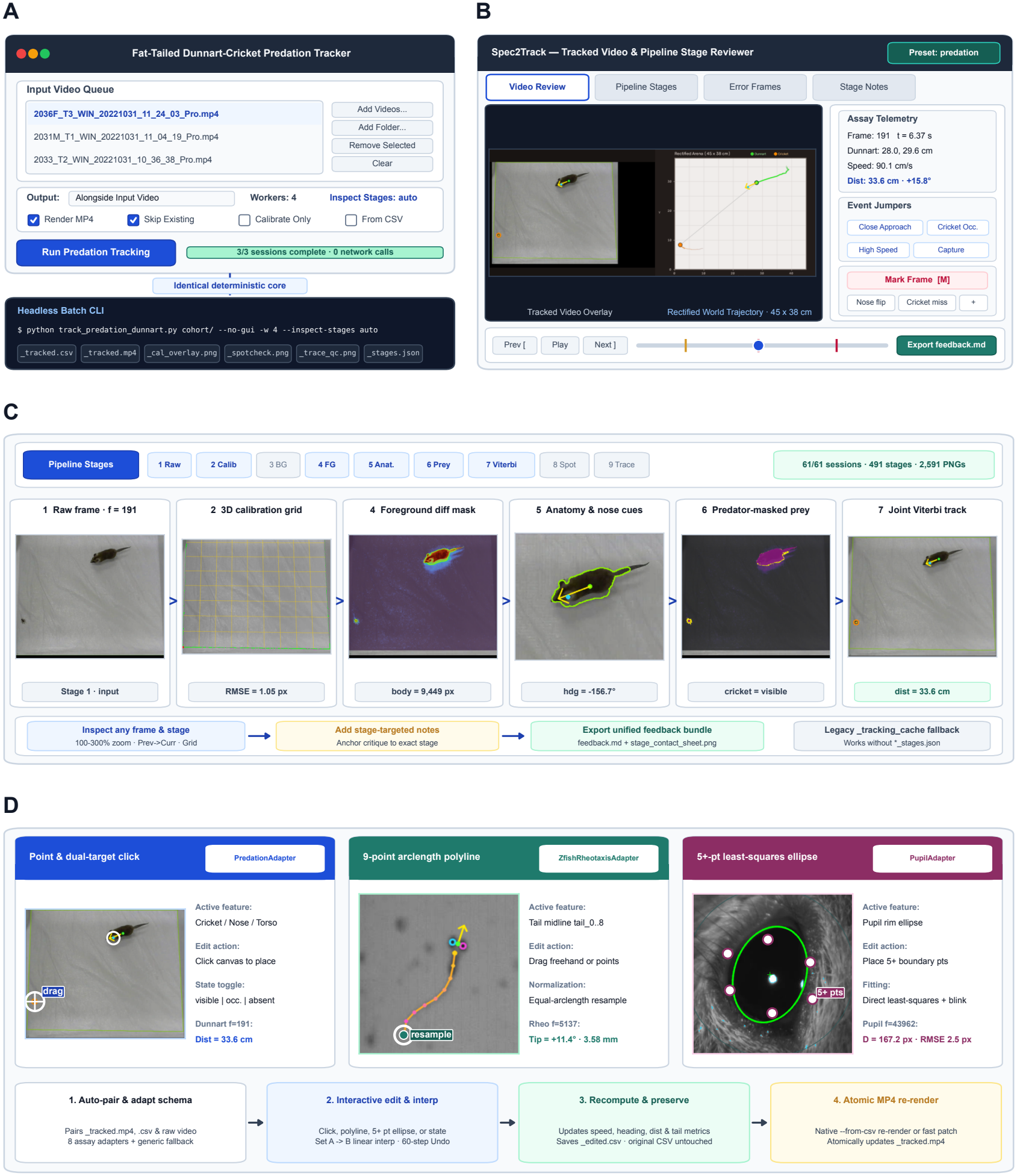
Zero-code user workflow, assay-adaptive quality control, stage-by-stage pipeline inspection, and non-destructive trajectory editing. **(A)** Embedded desktop tkinter GUI and identical headless batch CLI (track_predation_dunnart.py shown as representative across all 10 scripts), supporting file queuing, multi-worker batching, --from-csv re-rendering, and optional --inspect-stages auto capture alongside deterministic CSV, MP4, and self-QC outputs. **(B)** Dual-mode reviewer (review_tracked_video.py, *Video Review* tab) auto-detecting assay schemas, telemetry, synchronized rectified arena maps (45 × 38 cm; Dunnart Predation frame 191), and behavioral event jumpers, with single-key interval flagging (M) and feedback.md / contact-sheet export. **(C)** *Pipeline Stages* inspection tab backed by strictly additive --inspect-stages auto export across all 10/10 frozen scripts (verified on 61/61 recordings; 491 stages, 2,591 PNGs, zero output changes). Six representative stages for Dunnart Predation frame 191 trace raw input (1), 3D calibration grid (2; RMSE = 1.05 px), foreground mask (4), anatomy/snout cues (5), predator-masked prey detection (6), and joint Viterbi tracking (7), with zoom, stage-anchored notes, and legacy _tracking_cache/ fallback. **(D)** Schema-adaptive trajectory editor (edit_tracked_video.py) across eight assay adapters plus a generic fallback, supporting point/dual-target clicks (PredationAdapter), 9-point arclength-resampled polylines (ZfishRheotaxisAdapter), and 5+-point least-squares ellipses with blink toggling (PupilAdapter), saving derived metrics to _edited.csv (leaving original CSVs intact) before atomically updating _tracked.mp4.

Unlike neural networks whose internal errors are difficult to diagnose, Spec2Track exposes every intermediate classical vision step directly inside the reviewer’s Pipeline Stages tab (Fig 7C). Strictly additive stage export (--inspect-stages auto) is implemented across all 10 frozen trackers and verified across all 61 real recordings (491 stages and 2,591 lossless stage images) without altering deterministic CSV outputs. Users can inspect calibration grids, foreground masks, anatomical cues, predator-masked prey candidates, and final trajectory locks sequentially or side by side, zoom into fine features, attach notes to specific stages, and export unified feedback bundles—supporting both targeted Phase 1 debugging and transparent post-hoc scientific verification.

For the rare frames that remain genuinely ambiguous even after validation, a schema-adaptive editor (edit_tracked_video.py) provides non-destructive manual overrides across eight auto-detected assay adapters plus a generic fallback (Fig 7D). Depending on the assay, users can reposition individual or paired targets, redraw nine-point tail midlines with automatic equal-arclength resampling, or fit pupil ellipses from five or more boundary clicks with blink toggles, aided by linear frame-range interpolation and 60-step undo/redo. Saving automatically recomputes derived kinematics (speed, heading, inter-target distance, and tail angles), writes a separate <stem>_edited.csv so the original deterministic *_tracked.csv remains untouched, and atomically updates the annotated MP4 via native --from-csv replay or overlay patching. Together, these tools close the loop from plain-English specification to reproducible batch analysis, transparent visual auditing, and traceable curation of edge cases without requiring biologists to write or edit tracking code.

## Discussion

Spec2Track reframes automated behavioral tracking around a specification-driven compilation paradigm that decouples multimodal AI reasoning during development from deterministic physical measurement at scale. Biologists already understand the physical and optical structure of their assays—the dimensions of an arena and its reflective walls, the anatomy of an eye or body plan, and whether synchronization flashes, occlusions, or empty-arena intervals can occur—yet have lacked a practical way to formalize those invariants into robust vision software without specialist engineering. Invoked once during development from a structured two-layer specification, 2–3 raw videos, and closed-loop visual review, a general-purpose MLLM compiles those constraints into frozen classical vision software carrying no neural weights, stochastic calls, or network dependencies—eliminating manual pose labeling and cross-rig retraining while enforcing physical invariants directly inside fast, offline CPU trackers.

Our architectural and prospective ablation analyses clarify why specification-driven compilation succeeds rather than behaving like fragile ad hoc code generation. Whereas visual program-synthesis frameworks such as ViperGPT [50] and VisProg [51] generate per-query scripts at inference time that invoke neural vision modules on each image, Spec2Track compiles experimental specifications once during development into frozen, neural-free classical software. Across 10 assays and three vertebrate species, single-animal tracking— and modular two-animal extensions—decomposed into the same seven classical vision stages spanning synchronization, metric calibration, background modeling, distractor masking, anatomical landmarking, topologically constrained trajectory inference, and kinematic self-QC. Structuring prompts around physical invariants and packaging standards rather than solver recipes allowed five independent commercial, open-weight, and lightweight MLLMs to converge onto the same functional architecture while writing distinct implementations. Upfront specifications (spec.md) and brief visual review served complementary roles: upfront priors prevented global coordinate, handedness, and 3D calibration failures that visual feedback alone did not repair, whereas a single round of frame-grounded review resolved subtle optical and postural edge cases. Exposing intermediate stages directly inside review_tracked_video.py (--inspect-stages) further turns any residual error into a directly inspectable processing step rather than an opaque neural failure.

Our benchmarks define complementary roles for Spec2Track and learned neural networks while showing that specification-driven compilation covers a broad swath of quantitative behavioral neuroscience. Most laboratory paradigms—calibrated 2D and 3D arenas, mazes, defensive escape, foraging, predator–prey interactions, head-fixed pupillometry, and larval or adult aquatic kinematics—possess clear physical and optical structure that Spec2Track exploits directly without manual labels, excelling wherever laboratories face frequent camera or lighting changes, large multi-hour cohorts, high-frame-rate recordings, tight compute budgets, or strict repeatability requirements. Conversely, supervised, synthetic-data [52], and pretrained neural networks retain an advantage for fine unconstrained landmarks within a matched training domain, densely articulated multi-joint kinematics (such as paw digits [13], whiskers [33], or grooming sub-syllables [5, 14]), and heavily overlapping social huddles in cluttered or dynamic naturalistic scenes [10–12]. Practically, reliable compilation depends on complete upfront specifications in spec.md, visual verification on development recordings (with standard safety review of synthesized scripts), and sufficient MLLM capacity—since lightweight vision models remain limited on complex 3D and 500 Hz assays even with non-prescriptive protocol safeguards.

In interpreting these benchmarks, two comparator details merit note. First, our 14 DeepLabCut and SLEAP baselines reflect previously trained laboratory networks (predominantly ResNet-50) rather than newer pose architectures such as DeepLabCut 3.0 HRNet or Lightning Pose [7]. Even when augmented with Spec2Track’s calibrated arena bounds and temporal filtering (S2 Table), however, DeepLabCut retained substantial multi-frame dropout, empty-arena phantoms, in-bounds distractor locks, and right-eye Pupil collapse—underscoring that Spec2Track’s advantage comes not just from eliminating repeated manual labeling (∼26–32 h) and GPU retraining (∼46–48 h) across rig shifts, but from compiling calibration, synchronization, and presence rules directly into one auditable script. Second, while fine-tuning SuperAnimal or pairing SAM 2.1 with an object detector and re-prompting logic could mitigate some zero-shot lighting and occlusion dropouts, doing so reintroduces training or pipeline complexity without resolving GPU reliance, cross-hardware drift, or missing 3D calibration.

Beyond task-specific supervised networks, Spec2Track offers a distinct alternative to running zero-shot foundation models [19, 20, 22], conversational behavioral interfaces and agents [23, 25, 26], or generative video in-context learners [27] at inference time. Runtime foundation and video-generation models offer broad visual flexibility on short clips, yet at experimental scale pixel-space prediction and zero-shot inference remain vulnerable to prompt and sampling variance, LLM non-determinism, cross-hardware floating-point drift, missing 3D calibration or stimulus synchronization, model deprecation, and prohibitive per-minute API costs across large datasets [27, 53]. Separating stochastic multimodal reasoning at compile time (Phase 1) from frozen deterministic measurement at runtime (Phase 2) instead delivers fast offline execution, zero marginal cost, permanence, and line-level auditability even as underlying MLLMs evolve. The two approaches can also combine directly: future workflows can use zero-shot segmenters or few-shot video models during Phase 1 to bootstrap difficult articulated regimes, or pair Spec2Track’s calibrated 3D geometry, presence gating, and self-QC framework with compact learned landmark modules where fine multi-joint pose is needed.

Finally, freezing each tracker alongside its human-readable specification strengthens practical reproducibility across laboratories [8, 29, 54–56]. Rather than archiving opaque weights tied to specific GPU drivers and deep-learning stacks, investigators can share a single auditable Python file and its plain-English spec.md that any collaborator can execute offline on a standard CPU to reproduce bit-identical trajectories, inspect intermediate stages visually, and document rare manual overrides in separate edited CSVs. More broadly, the pattern of generalist compilation during development paired with frozen deterministic execution at runtime offers a portable template for quantitative experimental biology—applicable whenever scientists can articulate experimental physics and failure modes in natural language but require fast, transparent, and permanently reproducible analysis software.

## Materials and Methods

### Ethics statement and behavioral video datasets

All behavioral video recordings analyzed in this study were previously acquired under animal protocols approved by the Institutional Animal Care and Use Committee (IACUC) at Washington University in St. Louis (protocol numbers 23-0116 and 26-0266) in accordance with National Institutes of Health guidelines. The present work performed retrospective computational analysis on archived recordings and involved no additional animal procedures.

Across the study, we compiled and evaluated 10 behavioral assays spanning 61 recordings (3.19 million total frames) across three vertebrate species—laboratory mice (*Mus musculus*), fat-tailed dunnarts (*Sminthopsis crassicaudata*), and larval and adult zebrafish (*Danio rerio*):

- **Mouse H-Box foraging:** Six overhead wide-angle infrared (IR) recordings (1000 × 300 px, 30 fps; 1, 401, 061 active frames plus 3, 129 pre-introduction empty-arena frames) in a three-compartment arena (20 × 20 cm refuge, 35 × 5 cm connecting corridor, 15 × 15 cm feeding zone, 35 cm wall height) under alternating dark and visible-light epochs.
- **Mouse Open-Field spotlight avoidance:** Eleven overhead wide-angle IR recordings (640 × 480 px, 15 fps; 1, 186, 317 frames paired with companion FrameTimestamps.csv and LightEventLog.csv acquisition logs) in a 50 × 50 × 50 cm arena illuminated intermittently by a lower-right visible spotlight.
- **Mouse head-fixed pupillometry:** Six close-up side macro IR recordings (three left-eye and three right-eye views; 500 × 500 px, 60.06 fps; 497, 004 frames) incorporating visible-light stimulus steps and spontaneous eyelid blinks [33–35].
- **Mouse 3D vertical pole descent / visual cliff:** Six tilted overhead RGB recordings (696 × 392 px, 30 fps; 3, 536 total frames, 1, 830 active frames) in a 32 × 32 in (81.28 × 81.28 cm) two-plane checkerboard visual-cliff apparatus containing a central vertical pole and base cone [36].
- **Mouse looming defensive escape:** Nine off-axis red-illuminated RGB recordings (1280 × 720 px, 29.79 fps; 20, 436 frames) in a 60 × 20 cm reflective Perspex arena featuring an overhead threat mirror and a movable red shelter dome [37–39].
- **Mouse–cricket predation:** Five off-axis overhead RGB recordings (640×360 px, 30 fps; 2, 488 pre-capture frames) in a 45 × 38 cm arena with reflective Perspex walls and varied camera cropping [40, 43, 44].
- **Dunnart–cricket predation:** Five overhead RGB recordings of fat-tailed dunnarts (1280 × 720 px, 29.97 fps; 1, 616 pre-capture frames) in the 45 × 38 cm arena across varying camera viewpoints, crops, and lens distortion [45].
- **Larval zebrafish rheotaxis:** Seven overhead transilluminated monochrome recordings (1280 × 1024 px, 500.0 fps, fixed rectilinear scale 0.0313253 mm/px; 69, 986 frames) in an approximately 29 mm-wide microfluidic flow chamber bounded by top and bottom woven-mesh screens transitioning from static water (*t* < 10.0 s) to laminar flow (*t* ≥ 10.0 s) [46, 47].
- **Head-fixed larval zebrafish OKR and tail:** Three dorsal brightfield .avi recordings (1550 × 862 px, 10.0 fps; 3, 000 frames) of agarose-embedded larvae spanning 2× magnification shifts (inter-ocular distance IOD = 55–117 px) with white synchronization flashes [30–32].
- **Free-yaw adult zebrafish OKR:** Three dorsal brightfield .avi recordings (1260 × 937 px, 10.0 fps; 3, 000 frames) of agarose-embedded adults spanning 1.76× magnification variation (IOD = 380–675 px), agarose glare, synchronization flashes, and struggle bouts.

### Spec2Track two-layer compilation workflow and runtime contract

Spec2Track separates compile-time multimodal synthesis (Phase 1) from frozen deterministic execution (Phase 2). In Phase 1, a general-purpose multimodal large language model (MLLM) receives a fixed engineering protocol (Layer 1, spec2track_development_protocol.md), a seven-section plain-English assay specification (Layer 2, spec.md, instantiated from spec2track_assay_prompt.md), and 2–3 raw development videos with zero manual pose annotations (Box 1; complete verbatim templates are archived in the public repository). By design, neither layer names or prescribes specific computer-vision algorithms. After compiling a candidate script, experimentalists inspect development-set overlays and intermediate stages in review_tracked_video.py and return brief qualitative timestamped feedback under the label-free review contract summarized in Box 1.

| **Box 1.** Spec2Track two-layer prompt structure and visual feedback contract |
|---|
| **Layer 1 — Fixed Development Protocol (spec2track_development_protocol.md; assay-invariant)** |
| • *Compilation mandate:* Synthesize a single frozen, deterministic CPU-only Python script with zero runtime LLM, VLM, network, or random-number calls; never modify raw videos or companion logs. |
| • *Inspect-first grounding & data hygiene:* Visually inspect sample frames across start, middle, end, and all lighting/behavioral epochs before coding; ignore derived files (\*_tracked.\*, \*DLC\*, _tracking_cache/) and leave designated held-out record-ings sealed. |
| • *Physical-first invariants:* Parameterize sizes and gates in physical units (cm, mm) or per-video anatomical rulers (IOD); enforce glare-robust 2D/3D calibration, d*t*-scaled temporal continuity (reading FrameTimestamps.csv when present), and strict NaN rules for unmeasurable intervals. |
| • *Outputs, QC & CLI/GUI contract:* Emit unit-suffixed CSVs, cross-platform mp4v verification overlays, three self-QC images (_cal_overlay.png, _spotcheck.png, _trace_qc.png), optional strictly additive stage bundles (--inspect-stages), and a lazy-imported tkinter GUI paired with canonical CLI flags (--no-gui, --no-video, --calibrate-only, --from-csv, --skip-existing, --workers). |
| **Layer 2 — Seven-Section Assay Specification (spec.md; plain-English physics, zero solver recipes)** |
| 1. *Biological readout & priorities:* Primary metrics, formulas, and accuracy-critical transitions (e.g., shelter entry, capture strike). |
| 2. *Recordings & splits:* Development files, raw-input exclusion rules, companion logs, cross-session variations, and sealed held-out files. |
| 3. *Target anatomy & kinematics:* Landmarks, optical cues (e.g., dark medial RPE vs. transparent cornea dome), and motion bounds. |
| 4. *Optics, geometry & axes:* Viewpoint/lens, physical arena dimensions, plane heights (*Z* = 1.5 cm torso, *Z* = 0.0 cm cricket), origin, +CCW angles, and dorsal left_eye/right_eye handedness. |
| 5. *Illumination, stimuli & distractors:* Base lighting, stimulus/sync timing, and artifacts to ignore (wall reflections, glare, bubbles, meniscus stripes). |
| 6. *Edge-case state machine:* Explicit NaN states (not_present, blink, flash, struggle) vs. bridged states (occluded, interpolated). |
| 7. *Outputs & QC targets:* Domain CSV columns, verification movie layout/stride, and quantitative acceptance tolerances. |
| **Phase 1 Visual Feedback Contract (review_tracked_video.py export or short timestamped note)** |
| • *Allowed input:* Brief qualitative description of failures on development videos plus 5–8 flagged frames or intervals (<stem>_feedback.md and contact-sheet crops) to guide general logic fixes and regression checks. |
| • *Excluded input:* Zero ground-truth pixel/metric coordinates, calibration matrices, code snippets, CV algorithm prescriptions, or held-out video observations. |

Once validated on the development videos, each tracker is frozen alongside its spec.md. In Phase 2, all 10 canonical scripts execute offline under Python 3.12.16 using only the Python standard library and six pinned CPU scientific packages (opencv-python==5.1.0.95, numpy==2.5.5, scipy==1.18.1, pandas== 2.3.3, matplotlib==3.11.2, pillow==13.0.0), with zero neural weights, random-number calls, or network dependencies.

### Static AST auditing, seven-stage taxonomy, and prompt-provenance analysis

Static code audits were performed using Python’s ast module via analyze_script_convergence.py against a manually line-verified operation registry (verified_operation_registry.json) across 39 Python scripts: the 10 canonical Spec2Track scripts (9 distinct evolutionary lineages after disclosing and deduplicating the track_predation_mouse.py/track_predation_dunnart.py sibling pair at 0.8500 top-level symbol Jaccard vs. 0.2287 mean across non-sibling pairs), 18 Cohort B final archived scripts across Minimal and five structured MLLMs × three assays, and 11 distinct Turn-0 snapshots (868 unique top-level def/class symbols; 0 unclassified symbols). AST checks verified zero forbidden deep-learning, VLM, or network imports (torch, tensorflow, keras, onnxruntime, ultralytics, deeplabcut, sleap, transformers, timm, mmpose, mediapipe, openai, anthropic, google, vertexai, requests, urllib, httpx, aiohttp), zero random-number imports or calls, and zero AST anchor line-range mismatches.

Each script was decomposed at three levels: (i) Level 1 macro stages (S1 input/sync, S2 calibration/optics, S3 background/drift, S4 detection/masking, S5 anatomy/landmarks, S6 temporal/state, S7 kinematics, self-QC, and UI infrastructure) quantified by top-level symbol lines of code; (ii) Level 2 functional operations (op01–op30), analyzed separately as 28 Core CV operations (op01–op28) versus all 30 operations including protocol ecosystem operations (op29–op30) and audited via runtime call graphs so dead-code or overlay-only fits were scored as inactive; and (iii) Level 3 mathematical instantiations linked to held-out accuracy metrics. Cross-model functional convergence across the five MLLMs was quantified by unanimous (5/5) and majority (≥ 4/5) adoption rates, mean pairwise Jaccard similarity, pairwise percent agreement, chance-corrected Gwet’s AC1 [49], and top-level symbol-name lexical Jaccard. Programmatic whole-word scanning verified zero solver-recipe keywords across task prompts, and all 30 operations were attributed across four provenance classes (spontaneous CV priors, spec.md domain priors, Protocol Section 3 CV rules, and Protocol Section 4 ecosystem rules).

### Supervised and foundation-model comparator baselines

Across the nine supervised-paired assays (excluding 3D Pole Descent), Spec2Track was compared against 14 previously trained production laboratory networks: 12 DeepLabCut ResNet-50 models [9] trained for 100k–200k iterations (two in H-Box, one in Open-Field, one in Looming, one in Pupil, three in Mouse Predation, one in Dunnart Predation, one in Larval Rheotaxis, and two in Larval OKR) and two SLEAP models [11] in Adult OKR. Across the seven DeepLabCut assays with complete training logs (10 models), collaborators invested 2, 960–3, 320 manually labeled frames across 166–184 training videos (∼ 26–32 h of manual labeling and ∼ 46–48 h of GPU training; training-hour logs were unavailable for the two zebrafish OKR assays). DeepLabCut coordinates were evaluated unfiltered (*L* ≥ 0.0) and across confidence thresholds *L* ∈ {0.0, 0.2, 0.4, 0.6, 0.8, 0.9, 0.95}, using *L* ≥ 0.6 as the standard filtered baseline.

To test whether standard post-hoc filtering closes the gap without changing model weights, eval_dlc_postproc.py evaluated both *L* ≥ 0.6 and unfiltered (*L* ≥ 0.0) DeepLabCut outputs across the full-session spatial plausibility cohort (2, 616, 022 target-frames plus 3, 129 pre-introduction H-Box frames), the Mouse Pupil cohort (497, 004 frames), and the 338 blinded Tier 2 frames. For calibrated spatial assays, post-processing (i) masked coordinates > 1.5 cm outside Spec2Track’s calibrated arena bounds to NaN, (ii) applied a 5-frame centered rolling median filter (analogous to deeplabcut.filterpredictions) without dilating across dropouts, (iii) linearly interpolated strictly interior NaN runs of length ≤ 5 frames bounded on both sides by finite detections, and (iv) re-applied the > 1.5 cm arena-bounds mask. For Mouse Pupil, the same 5-frame centered rolling median and ≤ 5-frame interior linear interpolation were applied jointly to valid ellipse trajectories (*x*, *y*, diameter).

Two zero-shot foundation baselines were evaluated using the same calibrated geometry:

- **SuperAnimal-TopViewMouse [19]:** Evaluated via run_superanimal_benchmark.py and eval_superanimal_topview_extended.py using hrnet_w32 pose estimation paired with fasterrcnn_resnet50_fpn_v2 detection (default video_adapt=False, plus grayscale-input and video_adapt=True domain controls) across Looming, Mouse and Dunnart Predation, Open-Field, and H-Box (*L* ≥ 0.1 operating threshold and full confidence sweep).
- **Meta SAM 2.1 [20]:** Evaluated via eval_foundation_models.py (facebook/sam2.1-hiera-base-plus, eager bfloat16 with offload_video_to_cpu=True on an NVIDIA B300 SXM6 AC GPU) as unassisted single-click frame-0 propagation seeded from Spec2Track’s calibrated initial target coordinate(s) (one click in Looming; two clicks in Mouse and Dunnart Predation) without bounding boxes, re-prompting, or external detector pairing.

To guarantee metric parity across comparators, all pixel coordinates from DeepLabCut, SuperAnimal-TopViewMouse, SAM 2.1 mask centroids, and human annotations were unprojected through the identical Spec2Track 3D camera calibration, physical target heights (*Z* = 1.5 cm torso, *Z* = 0.0 cm cricket), and companion timestamp/stimulus logs (FrameTimestamps.csv, LightEventLog.csv).

### Three-tier validation, blinded multi-rater scoring, and physical plausibility audit

Tracking accuracy and reliability were evaluated across three complementary tiers alongside a full-session physical plausibility audit:

1. **Tier 1 (full-session coverage and biological endpoints):** Session-wide valid coverage and downstream biological readouts were computed via eval_vs_dlc.py, eval_rheotaxis.py (reporting acquisition-valid in-chamber field-of-view metrics alongside all-frame totals), eval_zfish_okr.py, and eval_pole_descent.py (checkerboard reprojection RMSE and shallow-quadrant landing). Evaluated endpoints comprised H-Box dark/light compartment occupancy, Open-Field spotlight occupancy, larval rheotaxis upstream alignment (cos(heading_rel_flow)), OKR conjugate eye angle and slow-phase speed, Looming shelter classification (F1 against three-rater consensus), and predator–prey distance (Pearson *r* against three-rater consensus).
2. **Tier 2 (blinded three-rater localization ground truth):** Stratified random sampling across routine and challenge epochs selected 338 frames across five core assays (80 Predation [40 mouse, 40 dunnart], 72 Looming, 66 Open-Field, 60 H-Box, and 60 Pupil). Three raters—one investigator (R1) and two independent blinded laboratory raters (R2 and R3)—scored identical randomized raw frames with hidden model outputs in adjudicate_blinded.py, marking predefined anatomical landmarks (torso midpoint excluding head and tail, nose/head, cricket centroid, or ≥ 5 pupil boundary points for least-squares ellipse fitting alongside visibility/blink classification). Following MARS [48], eval_multirater_consensus.py computed the three-rater median/majority consensus ground truth, pairwise inter-rater noise floors (specifically non-author R2–R3), author-excluded R2+R3 sensitivity checks, median/RMSE/95th-percentile localization errors, and pupil visibility Fleiss’ *κ* and Gwet’s AC1.
3. **Tier 3 (blinded A/B disagreement adjudication):** Large Spec2Track-versus-DeepLabCut discrepancies were sampled into 143 randomized, identically styled A/B image pairs (50 Predation, 45 Looming, 48 Pupil) with randomized Method A/Method B assignment. All three blinded raters independently scored each pair as Method A better, Method B better, Both wrong, or Unscorable. Decisive win rates were computed per rater, by three-rater majority (≥ 2/3), and on the R2–R3-agreed subset, with 95% Wilson score confidence intervals, two-sided exact binomial tests against *p*_0_ = 0.5 (scipy.stats.binomtest), unanimous (3/3) agreement counts, Fleiss’ *κ*, and Gwet’s AC1 [49].
4. **Physical and contextual plausibility audit:** Using eval_physical_plausibility.py across 36 calibrated spatial sessions (2, 616, 022 target-frames across H-Box, Open-Field, Looming, and Mouse/Dunnart Predation, plus 3, 129 pre-introduction empty H-Box frames and 69, 986 larval rheotaxis frames), we quantified: (i) out-of-arena localizations (> 1.5 cm outside calibrated floor bounds, plus H-Box perspective wall-overhang/reflection placements), (ii) single-frame non-stutter teleports (> 10 cm and > 20 cm per frame, plus direct 1-frame Refuge–Feeding Zone through-wall crossings in H-Box), (iii) cross-gap implausible speeds (> 150 cm/s), (iv) empty-arena phantom detections on not_present pre-introduction frames, and (v) missing-frame versus physical-violation Pareto frontiers across *L* ∈ {0.0, 0.2, 0.4, 0.6, 0.8, 0.9, 0.95}.

### Prospective ablation, five-MLLM generalization, and guarded-protocol benchmarks

To isolate the causal contributions of structured specifications, visual feedback, and model capacity, we ran a controlled prospective benchmark across three species and imaging regimes: Mouse H-Box (h_box_1..2 development; h_box_3..6 held out, with h_box_5..6 unseen mice), Dunnart Predation (predation_dunnart_1..2 development; predation_dunnart_3..5 unseen animals held out), and 500 fps Larval Zebrafish Rheotaxis (zfish_rheotaxis_1..3 development; zfish_rheotaxis_4 sealed unseen fish held out).

In the controlled ablation, minimal prompts (supplying only a one-sentence tracking goal, metric scale, exact CSV schema, and standalone CPU CLI requirements) were compared against structured_v2 prompts (filled seven-section spec.md plus spec2track_development_protocol.md) under the same MLLM (Gemini 4), yielding 12 frozen Turn-0 and Turn-1 scripts evaluated offline on 8 held-out recordings (921, 015 frames plus 64 blinded Tier 2 frames). Each (assay, arm) trajectory ran in a fresh session rooted exclusively inside an isolated sandbox containing only raw_dev/ recordings and its prompt file(s), preventing access to canonical scripts, comparators, or held-out videos. Turn-0 scripts were archived via archive_turn.py prior to any human review. Iterative feedback (maximum two turns, stopping early upon convergence) inspected only raw_dev/ outputs and was capped at 5–8 flagged frames or intervals plus one short qualitative paragraph, strictly excluding ground-truth coordinates, calibration matrices, code snippets, or algorithm prescriptions. All failures were classified using a standardized eight-category taxonomy.

Cross-model transfer was tested using identical isolated sandboxes across five MLLMs spanning commercial, open-weight, and lightweight tiers (Gemini 4, Opus 5.5, GPT-6.2 Sol, Kimi-K3.1, and glm5.3-flash; 15 structured sandboxes, 27 evaluated turns, 951, 009 held-out frames including the four-fish structured_v3 rheotaxis cohort zfish_rheotaxis_4..7). A targeted follow-up (eval_guarded_followup.py) tested six non-prescriptive, assay-invariant protocol guards adding zero solver keywords (single-source-of-truth transform wiring, shift-tested multi-frame calibration, non-fatal QC reporting, explicit FrameTimestamps.csv d*t* and smoothing, and full-recording angular continuity) across four isolated sandboxes (Kimi-K3.1 H-Box; glm5.3-flash H-Box, Dunnart Predation, and Rheotaxis).

### Throughput, cross-hardware determinism, cost scaling, and zero-code utilities

Single-core CPU throughput and bit-identical repeatability were benchmarked across all 10 frozen canonical scripts using eval_throughput_determinism.py. Each script was executed twice sequentially offline on one CPU core (--workers 1 --no-video) of an Apple M4 Max workstation (16-core ARM64, macOS 26.7.3, Python 3.12.16) across 415, 157 total frames per pass. Repeatability was verified via SHA-256 CSV file checksums and element-wise equality (0.0 maximum numeric difference and zero string mismatches).

To separate startup and calibration overhead from steady-state tracking speed and quantify cross-hardware drift, bench_local_m4_throughput.py evaluated three matched Looming/Predation clips (182 frames) and all 19 Looming/Predation sessions (27, 164 frames) across Apple M4 Max CPU, Apple M4 Max GPU (MPS), and an NVIDIA B300 SXM6 AC GPU. Cross-hardware coordinate drift (M4 Max vs. B300) was measured for SuperAnimal-TopViewMouse and SAM 2.1 relative to Spec2Track (0.00 px). Marginal runtime cost scaling for generative video in-context learners was projected onto the 1, 318-min Open-Field cohort using published per-minute API rates ($9.64/min for Omni 1.1 and $40.82–$58.06/min for Seedance 2.5 [27]).

Finally, two assay-adaptive desktop utilities support zero-code quality control and curation. review_tracked_video.py auto-detects CSV schemas to display tracked overlays alongside synchronized rectified arena maps, live behavioral telemetry, event jumpers, single-key interval flagging (<stem>_feedback.md and PNG contact sheets), and a Pipeline Stages tab reading strictly additive --inspect-stages auto manifests (<stem>_stages.json, schema version 1.0), verified across all 10 canonical scripts and 61 recordings (491 stages and 2,591 lossless PNGs with zero changes to deterministic CSV outputs). edit_tracked_video.py provides non-destructive manual overrides across eight auto-detected assay adapters plus a generic fallback, recomputing derived kinematics into <stem>_edited.csv while leaving the original deterministic *_tracked.csv intact and atomically updating <stem>_tracked.mp4 via native --from-csv replay or overlay patching.

### Use of artificial intelligence tools

Multimodal large language models were integral to Phase 1 compile-time synthesis and cross-model benchmarking as described above (Gemini 4, Opus 5.5, GPT-6.2 Sol, Kimi-K3.1, and glm5.3-flash); no AI models, neural weights, or network calls execute during Phase 2 tracking. In addition, Gemini 4 assisted with developing companion utility, benchmarking, and with editing the manuscript text. All synthesized code, benchmark analyses, numerical values, and references were independently inspected, audited (via static AST verification, SHA-256 repeatability tests, and blinded three-rater human validation), and verified by the authors, who take full responsibility for the integrity and accuracy of the work.

## Acknowledgments

We thank Dr. Pratyush Ramakrishna for helpful discussions. This work was supported by National Institutes of Health grants R01EY026978, R01EY027411, R01EY034001, and T32EY013360 (to D.K.), R01EY036090 (to T.Y.), and R01DC016413 and R01NS130483 (to M.B.).

## Author contributions

D.K. conceived the study, designed the Spec2Track framework and prompt architecture, developed and validated all tracking, review, editing, and benchmarking software, performed all analyses and visualizations, and wrote the manuscript. J.-K.C., X.S., C.-I.L., J.K., A.B., T.Y., and M.B. provided behavioral video recordings and supervised tracking annotations.

## Competing interests

The authors have declared that no competing interests exist.

## Data and code availability

All Spec2Track source code—including the 10 frozen standalone trackers, the fixed development protocol (spec2track_development_protocol.md), the assay prompt template (spec2track_assay_prompt.md), assay specifications (spec.md), desktop review and editing utilities (review_tracked_video.py, edit_tracked_video.py, convert_avi_to_mp4.py), and benchmarking, ablation, and AST-auditing scripts—is publicly available under an MIT license at https://github.com/kerschensteinerd/Spec2Track, with documentation on the project page (https://kerschensteinerd.github.io/Spec2Track/). All summary numerical source data underlying the manuscript figures and benchmark tables are provided in the repository and supporting datasets.

## Supporting Information

This section provides Supplementary Figures **S1 Fig–S4 Fig** and Supplementary Tables **S1 Table–S2 Table**. The full verbatim prompt templates (spec2track_development_protocol.md and spec2track_assay_prompt.md) and numerical source data underlying all figure panels are archived in the public repository (https://github.com/kerschensteinerd/Spec2Track).

**S1 Fig.**
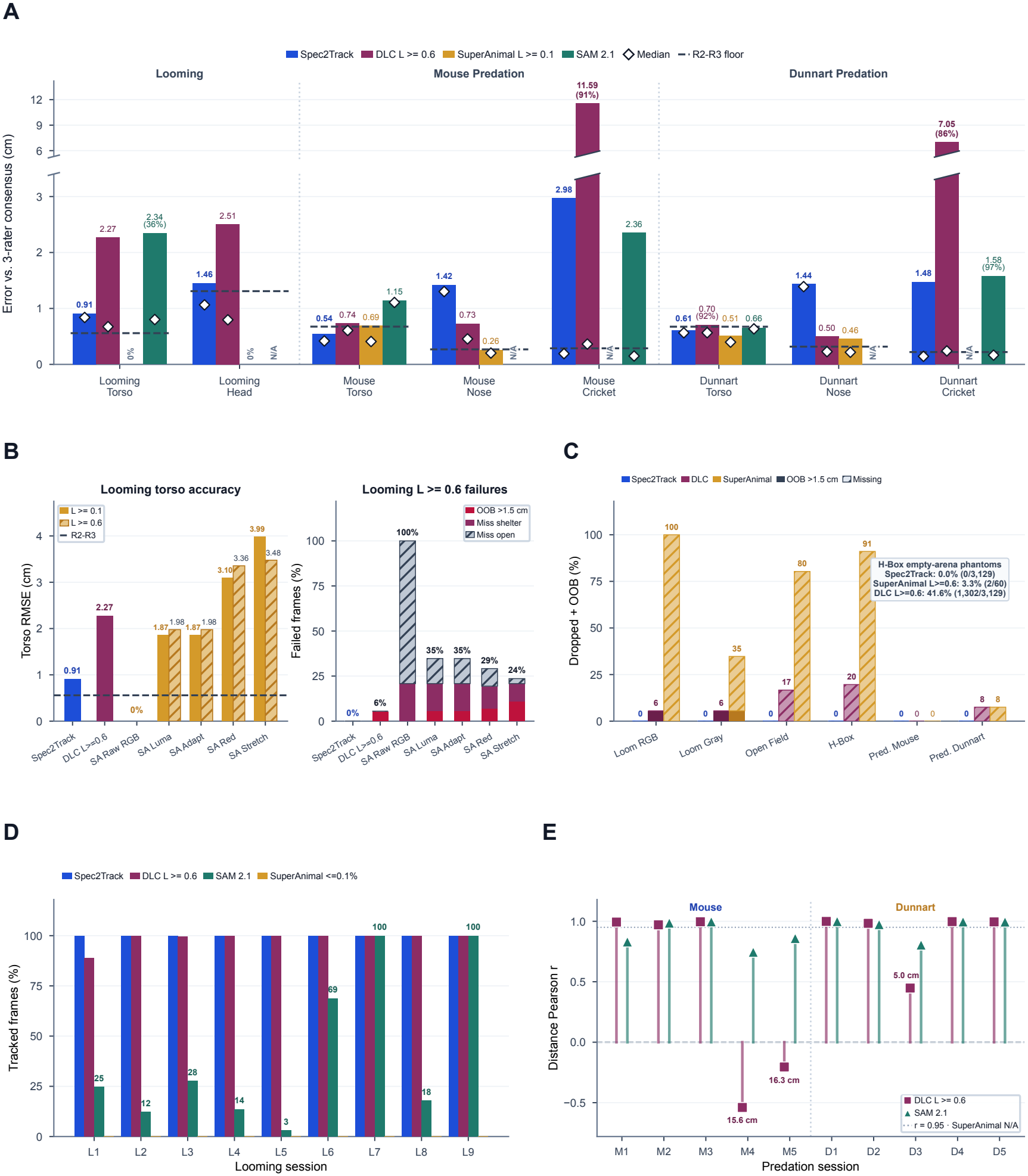
Four-way foundation-model accuracy, Looming grayscale/adaptation controls, top-view failure taxonomy, and per-session benchmarks. **(A)** Tier 2 localization RMSE (cm, bars; diamonds, medians) against 3-rater consensus across eight Looming (*n* = 72 torso, 70 head) and Predation (*n* = 40 mouse, 40 dunnart) landmarks alongside the R2–R3 noise floor (dashed; broken Y-axis shows DLC *L* ≥ 0.6 cricket outliers at 11.59 and 7.05 cm). Percentages mark < 98% coverage; N/A, unsupported landmark. Learned CNNs retain tighter predator nose precision (SuperAnimal 0.26/0.46 cm, DLC 0.73/0.50 cm vs. 1.42/1.44 cm Spec2Track), whereas Spec2Track holds 100% coverage (0.54–0.91 cm torso RMSE). **(B)** SuperAnimal-TopViewMouse Looming controls (*n* = 72): grayscale conversion (SA Luma, SA Adapt) restores 84.7% detection at *L* ≥ 0.1 (1.87 cm RMSE), yet *L* ≥ 0.6 still fails on 34.7% of frames (5.6% OOB, 15.3% shelter, 13.9% open) vs. 0% for Spec2Track. **(C)** Stacked failures (Missing hatched + OOB > 1.5 cm solid) across all six top-view rig conditions (five assays; 346 evaluated frames); *inset:* H-Box empty-arena phantoms (Spec2Track 0.0%, SuperAnimal 3.3%, DLC 41.6%). **(D)** Per-session Looming coverage (L1–L9, 20, 436 frames): 1-click SAM 2.1 drops after shelter occlusion in 7/9 sessions (3%–69%) and raw-RGB SuperAnimal yields 0%–0.1%. **(E)** Per-session Predation distance Pearson *r* vs. Spec2Track (M1–M5, D1–D5; 4, 104 frames), showing SAM 2.1 unoccluded agreement (*r* = 0.75–0.999) vs. DLC distractor collapses on M4 (−0.54), M5 (−0.20), and D3 (0.45).

**S2 Fig.**
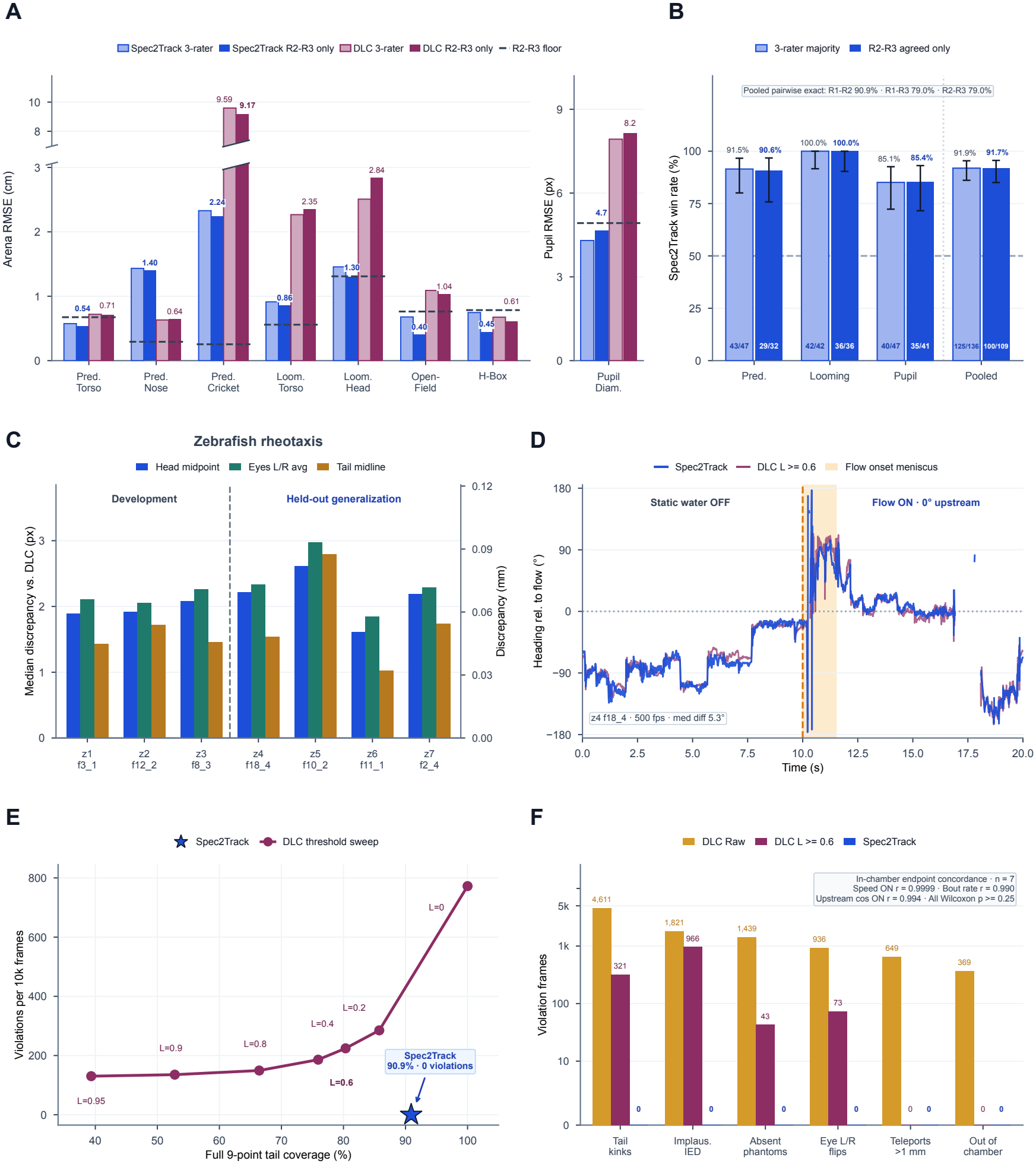
Author-excluded multi-rater sensitivity analysis and 500 fps larval zebrafish rheotaxis validation. **(A)** Tier 2 localization sensitivity comparing 3-rater consensus (R1+R2+R3, light bars) against author-excluded R2+R3 consensus (solid bars) across seven arena landmarks (*left*, cm, 278 frames; broken Y-axis) and Pupil diameter (*right*, px, 49 visible frames) with the R2–R3 noise floor (dashed). Excluding R1 preserves every Spec2Track margin (0.40–0.86 cm torso RMSE vs. 9.17 cm DLC cricket and 2.35 cm Looming RMSE). **(B)** Tier 3 blinded A/B win rates (±95% Wilson CIs; dashed, 50%) for 3-rater majority vs. R2–R3-agreed pairs: Predation (91.5% vs. 90.6%), Looming (100.0% vs. 100.0%), Pupil (85.1% vs. 85.4%), and Pooled (91.9%, 125/136 vs. 91.7%, 100/109); *top box:* pairwise exact agreement (79.0%–90.9%). **(C)** Larval rheotaxis spatial concordance vs. DLC *L* ≥ 0.6 (69,986 frames, seven fish; z1–z3 dev, z4–z7 held out): head (1.61–2.61 px), eyes (1.84–2.97 px), and tail midline (1.03–2.80 px; 0.0313 mm/px). **(D)** Held-out trial (z4: f18_4, 100 Hz stride) showing heading relative to flow (0° upstream) across static water, meniscus onset (amber), and Flow ON (5.32° median difference vs. DLC). **(E)** Full 9-point tail coverage vs. violations/10k across DLC *L* = 0.0–0.95 (dropping to 39.3% coverage with 130.3/10k violations at *L* = 0.95) vs. Spec2Track (90.9% tail, 97.9% head, 0 violations). **(F)** Violation breakdown across 69, 986 frames (DLC Raw, DLC *L* ≥ 0.6, Spec2Track 0 across all six categories); *top box:* 7-fish endpoint concordance (speed *r* = 0.9999, bout rate *r* = 0.990, upstream index *r* = 0.994, all paired Wilcoxon *p* ≥ 0.25).

**S3 Fig.**
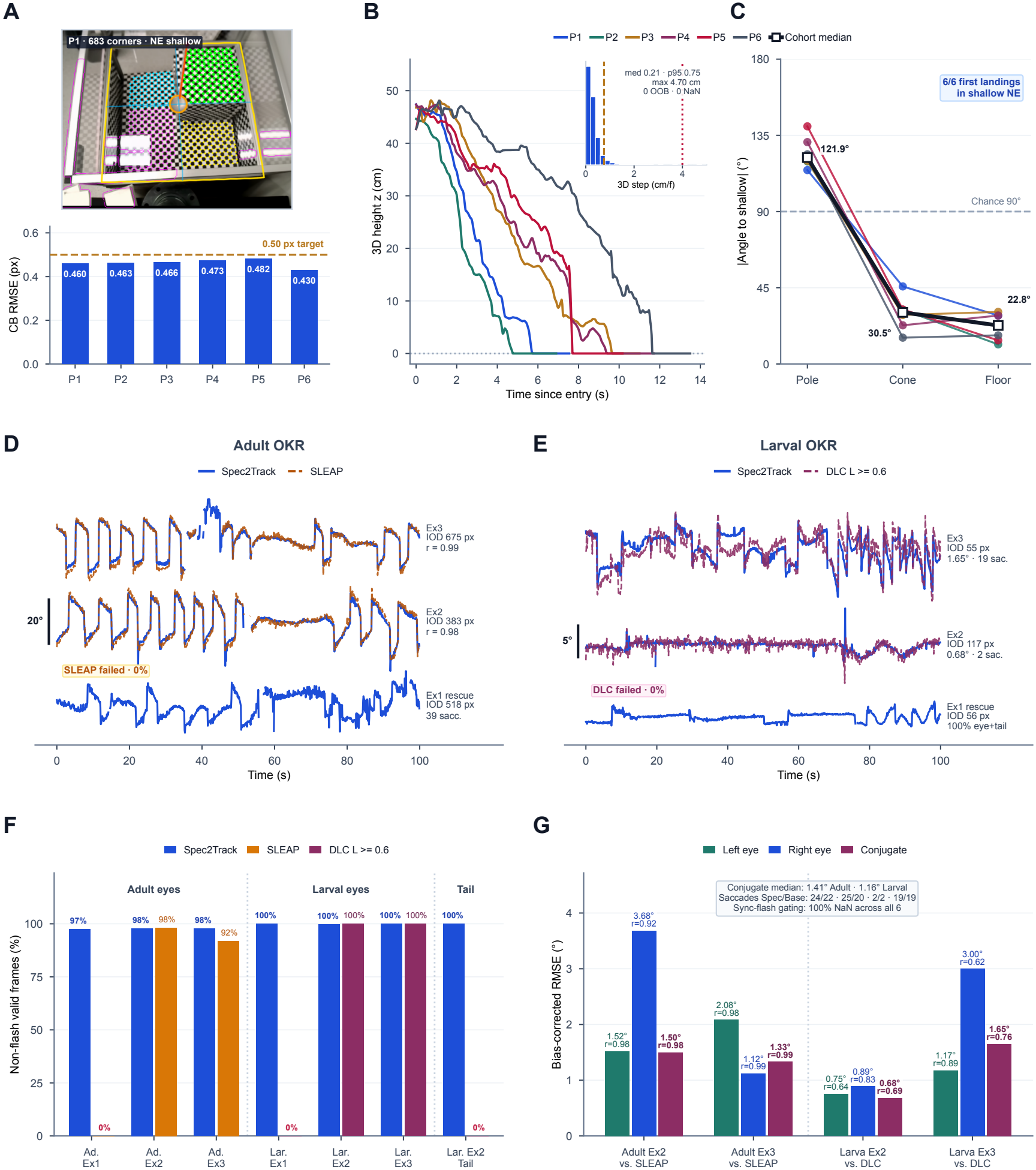
Mouse 3D Pole Descent geometric validation and adult/larval zebrafish optokinetic reflex tracking. **(A)** Multi-plane 3D checkerboard calibration in Pole Descent (P1–P6, 3, 536 total / 1, 830 active frames; no supervised baseline): representative P1 overlay (683 corners; *top*) and reprojection RMSE across sessions (0.430–0.482 px, median 0.465 px, all < 0.50 px target; *bottom*). **(B)** 3D vertical descent traces *z* (*t*) (pole → cone → floor) and active step-size histogram (*inset*, *n* = 1, 824 transitions; median 0.214 cm/frame, p95 = 0.753 cm/frame, 0 OOB frames, 0 teleports > 8 cm). **(C)** Orientation to the shallow NE quadrant (|angle_to_shallow_deg|) across Pole, Cone, and Floor stages (medians 121.9° → 30.5° → 22.8°; dashed, 90° chance), with 6/6 mice landing in the shallow quadrant. **(D)** Adult zebrafish OKR conjugate eye traces (Spec2Track cobalt vs. SLEAP amber; 1, 000 frames each; scale bar, 20°): concordance across 1.76× magnification (Ex2 *r* = 0.98, 1.50°; Ex3 *r* = 0.99, 1.33°) and Ex1 rescue (0% SLEAP, 39 saccades). **(E)** Larval zebrafish OKR traces (Spec2Track cobalt vs. DLC *L* ≥ 0.6 plum; scale bar, 5°) across 2.12× magnification (Ex2 0.68°, *r* = 0.69 over a 2.1° range; Ex3 1.65°) plus Ex1 rescue (0% DLC). **(F)** Non-flash eye coverage across all six OKR recordings (97.5%–100.0% Spec2Track) and larval tail tracking (100% Spec2Track vs. 0% DLC *L* ≥ 0.6 on Ex2). **(G)** Bias-corrected RMSE and Pearson *r* across the four paired recordings (median conjugate RMSE 1.41° adult, 1.16° larva; 100% sync-flash NaN gating).

**S4 Fig.**
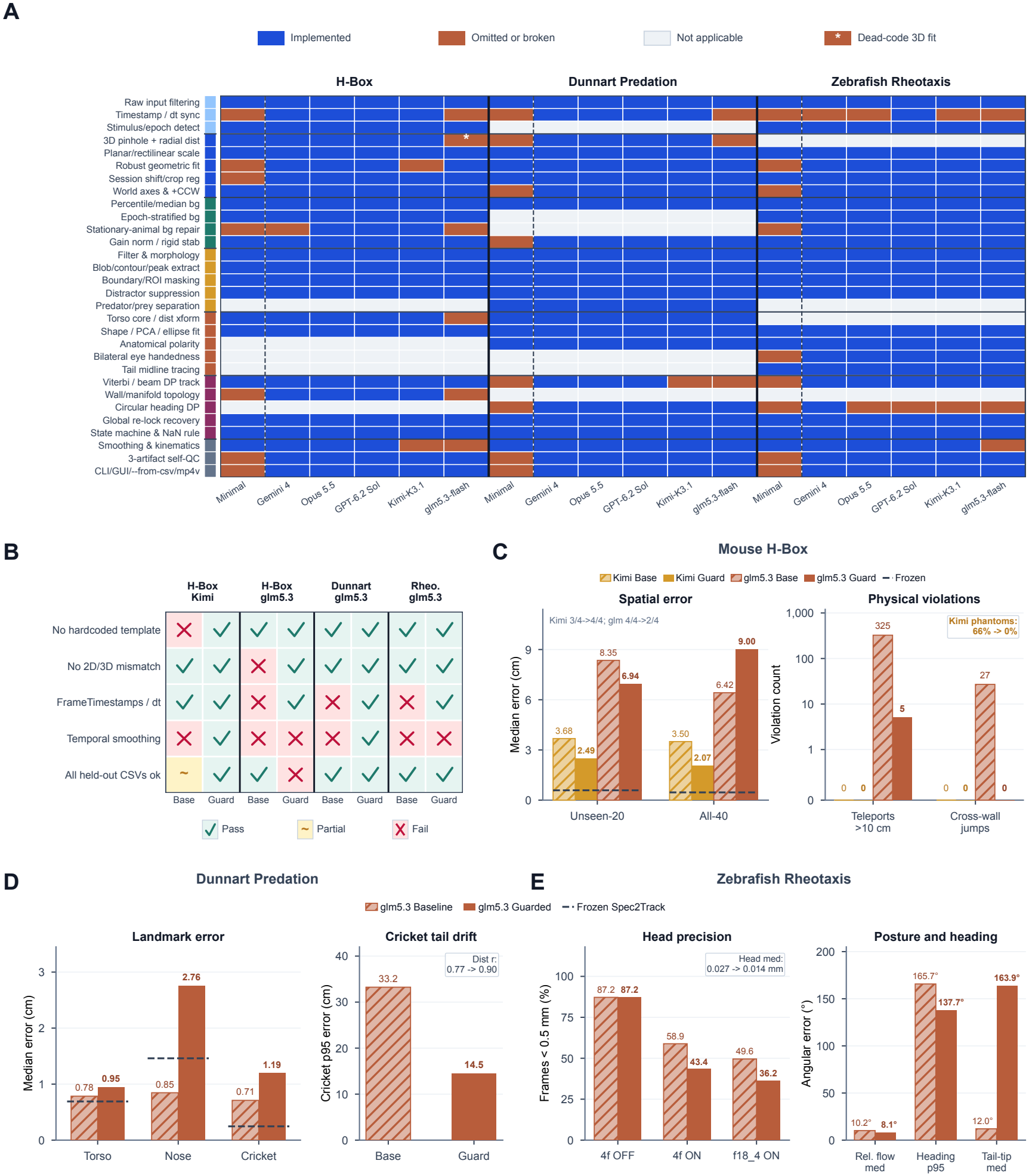
Cross-model Level-3 operation blueprint and guarded-protocol follow-up testing structural safeguards vs. model capacity. **(A)** Final-turn presence/absence matrix across all 30 AST-verified operations (stages S1–S7) for the Minimal arm (Gemini 4) and five structured MLLMs across H-Box, Dunnart Predation, and Rheotaxis. Frontier structured runs implement 21–24 applicable operations, whereas Minimal omits protocol/QC (op29–op30) and domain constraints, and glm5.3-flash leaves planar apply_hinv active in H-Box track_pass (*, op04). **(B)** Static and execution audit across four sub-frontier cells (Kimi-K3.1 H-Box; glm5.3-flash all three assays) comparing baseline (Base) vs. guarded (Guard, six non-prescriptive engineering safeguards): eliminating Kimi-K3.1’s hardcoded template (4/4 H-Box completion), resolving glm5.3-flash’s 2D/3D mismatch, and adding FrameTimestamps/dt scaling throughout. **(C)** Mouse H-Box before/after: Kimi-K3.1 lowers unseen error (3.68 → 2.49 cm) and phantoms (66% → 0%); glm5.3-flash cuts teleports (325 → 5) and cross-wall jumps (27 → 0) while completing 2/4 sessions (dashed, Frozen Spec2Track). **(D)** Guarded glm5.3-flash on Dunnart Predation: cutting cricket p95 drift (33.2 → 14.5 cm) improves distance concordance (*r* = 0.77 → 0.90; Torso/Nose/Cricket medians 0.95/2.76/1.19 cm). **(E)** Guarded glm5.3-flash on Rheotaxis: head median error (0.027 → 0.014 mm) and heading p95 (165.7° → 137.7°) improve, whereas Flow-ON precision (58.9% → 43.4%) and tail-tip polarity (12.0° → 163.9°) regress, showing safeguards cannot substitute for geometric model capacity.

**S1 Table.** Supervised DeepLabCut and SLEAP baseline provenance across all 10 behavioral assays. Spec2Track required 0 labeled frames, 0 h GPU training, and 0 retraining across all 10 assays.

| **Assay** | **Trained Baseline Models (*N* = 14)** | **Keypoints** | **Eval Scope (Sess. / Frames)** | **Labeled Training Data** | **Labeling + GPU Time** | **Observed Baseline Failures & Retraining** |
|---|---|---|---|---|---|---|
| **Mouse H-Box** | DLC (2): Hbox with lightNov18 (100k), Hbox_behaviorJun15 (100k) | 8 / 4 | 6 / 1,401,061 active | 120 frames (6 videos, 6 mice) | ∼1 h + ∼3 h GPU | 2 models needed; Jun15 drops to 12.5% valid on h_box_6; 41.6% phantoms; 327 OOB + 41 teleports (*L* ≥ 0.6) |
| **Mouse Open-Field** | DLC (1): JK_openfield_IRJan28 (100k) | 4 | 11 / 1,186,317 | 120 frames (6 videos, 6 mice) | ∼1 h + ∼3 h GPU | 17.9% missing frames (*L* ≥ 0.6; 16.7% Tier 2); glare and border dropouts |
| **Mouse Looming** | DLC (1): ChinI_loomingJan5 (100k) | 5 | 9 / 20,436 | 1,080 frames (54 videos, ∼18 mice) | ∼4 h + ∼12 h GPU | 1,271 (6.38%) Perspex wall-reflection snaps + 126 teleports (*L* ≥ 0.6; worsens to 8.39% at *L* ≥ 0.95) |
| **Mouse Pupil** | DLC (1): Ji-Kang PLROct1 (100k) | 8 (7 dedup.) | 6 (3 LE, 3 RE) / 497,004 | 200 frames (10 videos, 5 mice LE/RE) | ∼2 h + ∼3 h GPU (RTX A4000) | Collapses on RE views (87.4% LE vs. 11.2% RE median valid; 0.02% in pupil_3); 34.7% Tier 2 visible recall |
| **Mouse Predation** | DLC (3): CricketMar21 (100k), croppedCricketJul11 (120k), monsterCricketsJul12 (150k) | 5 | 5 / 2,488 pre-capture | 900 frames (45 videos, 12 mice) | ∼10 h + ∼8 h GPU | 3 models forced by border crops and cricket size; 11.4% cricket dropout; 9.59 cm pooled cricket RMSE (*L* ≥ 0.6) |
| **Dunnart Predation** | DLC (1): dunnartsJun17 (100k, light) | 5 | 5 / 1,616 pre-capture | 180 frames (9 webcam videos, 3 dunnarts) or 540 (27 3D videos, 10 dunnarts) | ∼2 h + ∼5 h GPU (or ∼6 h + ∼7 h) | Separate species, camera, and lighting models; 7.48% predator and 9.4% pooled cricket dropout (*L* ≥ 0.6) |
| **Zebrafish Rheotaxis** | DLC (1): 500fps_free-swimmingJun26 (200k) | 13 | 7 / 69,986 | 360 frames (36 videos × 10 frames) | ∼6–8 h + ∼12 h GPU | 24.1% full-tail dropout at *L* ≥ 0.6 (60.7% at *L* ≥ 0.95); 1,285 physical/anatomical violations (186.0/10k) |
| **Larval OKR & Tail** | DLC (2): OKR_larval_...Nov20, larval_OKRAug11 | 9 / 6 | 3 / 3,000 | Not logged | Not logged | 1/3 (Ex1) failed completely (0%); Ex2/Ex3 required separate models; 100% tail dropout on Ex2 (*L* ≥ 0.6) |
| **Adult OKR** | SLEAP (2): OKR_adult_2026-10-15-16_v2, ...-21-22 | 11 | 3 / 3,000 | Not logged | Not logged | 1/3 (Ex1) failed completely (0% vs. 97.5% Spec2Track); Ex2/Ex3 used separate models |
| **Mouse 3D Pole Descent** | None (no supervised baseline trained) | N/A | 6 / 3,536 (1,830 active) | N/A | N/A | Validated independently via 3D checkerboard (RMSE = 0.43–0.48 px) and 6/6 shallow landings |
| **Subtotal (7 logged DLC assays)** | **10 DLC models** | **4–13** | **49 / 3,178,908** | **2,960–3,320 frames (166–184 videos)** | **∼26–32 h + ∼46–48 h GPU** | **Repeated retraining across crops, lighting, prey size, and cameras (cf. Spec2Track: 0 labels, 0 h GPU)** |

*Note on predation retraining burden:* Because DeepLabCut required separate networks across camera setups, illumination (light vs. dark), border crops, cricket sizes, and species, collaborator J.K.'s six documented predation networks alone totaled 2,020 labeled frames and ∼32 h GPU training (including an additional 5-dunnart, 20-video, 400-frame, ∼12 h dark training cohort outside the light evaluation set).

**S2 Table.** Post-hoc filtered DeepLabCut control across full-session plausibility (2.62M spatial target-frames + 497k Pupil frames) and blinded Tier 2 consensus (338 frames). Post-processing applies Spec2Track’s calibrated arena bounds (> 1.5 cm mask), 5-frame centered rolling median filtering, and ≤ 5-frame interior linear interpolation (eval_dlc_postproc.py).

| **Cohort / Metric** | **Spec2Track** | **DLC (***L* ≥ 0.6**)** | **DLC (***L* ≥ 0.6**) + Post-Proc** | **DLC Raw + Post-Proc** |
|---|---|---|---|---|
| **A. Full-session spatial plausibility, pre-intro phantoms, and Pupil coverage** |  |  |  |  |
| **H-Box** (1.40M frames) | 0.00% miss; 0 OOB; 0 teleports | 21.86% miss; 327 OOB; 41 teleports | 21.44% miss; 0 OOB; 0 teleports | 5.56% miss; 0 OOB; 1,534 teleports (110 X-wall) |
| **H-Box pre-intro** (3,129 fr.) | 0.00% (0) phantoms | 41.61% (1,302) phantoms | 42.38% (1,326) phantoms | 59.32% (1,856) phantoms |
| **Open-Field** (1.19M frames) | 0.00% miss; 0 OOB; 0 teleports | 17.92% miss; 0 OOB; 3 teleports | 14.60% miss; 0 OOB; 0 teleports | 0.33% miss; 0 OOB; 4,172 teleports |
| **Looming** (20,436 frames) | 0.00% miss; 0 OOB; 0 teleports | 2.54% miss; 1,271 OOB; 126 teleports | 4.70% miss; 0 OOB; 0 teleports | 2.67% miss; 0 OOB; 0 teleports |
| **Predation Predator** (4,104 fr.) | 0.00% miss; 0 OOB; 0 teleports | 2.73% miss; 0 OOB; 0 teleports | 2.68% miss; 0 OOB; 0 teleports | 0.00% miss; 0 OOB; 0 teleports |
| **Predation Cricket** (4,104 fr.) | 0.00% miss; 0 OOB; 10 leaps | 9.38% miss; 59 OOB; 50 teleports | 6.43% miss; 0 OOB; 30 teleports | 1.63% miss; 0 OOB; 52 teleports |
| **All spatial combined** (2.62M) | 0.00% miss; 0 OOB; 10 leaps | 19.87% miss; 1,657 OOB; 220 teleports | 18.15% miss; 0 OOB; 30 teleports | 3.15% miss; 0 OOB; 5,758 teleports |
| **Mouse Pupil** (497,004 frames) | 95.90% valid (LE 96.74%, RE 95.10%, pupil_3 92.09%) | 44.08% valid (LE 87.37%, RE 11.20%, pupil_3 0.02%) | 48.53% valid (LE 92.64%, RE 16.92%, pupil_3 0.02%) | 98.08% valid (313.6 jumps> 10px/10k vs. 5.9 Spec2Track) |
| **B. Blinded Tier 2 three-rater consensus localization (RMSE / p95 / coverage)** |  |  |  |  |
| **H-Box torso** (*n* = 56 valid) | 0.75 / 1.47 cm (100.0%) | 0.67 / 1.08 cm (80.4%) | 0.67 / 1.08 cm (80.4%) | 8.56 / 3.63 cm (98.2%) |
| **Open-Field torso** (*n* = 66) | 0.68 / 1.45 cm (100.0%) | 1.09 / 1.87 cm (83.3%) | 0.98 / 1.67 cm (86.4%) | 7.12 / 7.92 cm (100.0%) |
| **Looming torso** (*n* = 72) | 0.91 / 1.38 cm (100.0%) | 2.27 / 3.92 cm (100.0%) | 0.79 / 1.24 cm (100.0%) | 0.79 / 1.24 cm (100.0%) |
| **Looming head** (*n* = 70) | 1.46 / 2.72 cm (100.0%) | 2.51 / 5.78 cm (98.6%) | 1.49 / 3.43 cm (98.6%) | 1.49 / 3.36 cm (100.0%) |
| **Predation torso** (*n* = 80) | 0.57 / 1.00 cm (100.0%) | 0.72 / 1.31 cm (96.3%) | 0.72 / 1.31 cm (96.3%) | 1.19 / 1.33 cm (100.0%) |
| **Predation nose** (*n* = 77) | 1.43 / 1.99 cm (100.0%) | 0.63 / 1.20 cm (100.0%) | 0.69 / 1.29 cm (100.0%) | 0.69 / 1.29 cm (100.0%) |
| **Predation cricket** (*n* = 70) | 2.33 / 4.09 cm (100.0%) | 9.59 / 25.74 cm (88.6%) | 9.35 / 25.33 cm (94.3%) | 9.11 / 24.94 cm (100.0%) |
| **Pupil diam** (*n* = 60, 49 vis.) | 4.30 px RMSE (93.9% vis. rec., 81.8% blink rec.) | 7.93 px RMSE (34.7% vis. rec., 90.9% blink rec.) | 7.60 px RMSE (42.9% vis. rec., 72.7% blink rec.) | 28.49 px RMSE (100.0% vis. rec., 0.0% blink rec.) |

## Notes

https://kerschensteinerd.github.io/Spec2Track/

### Competing Interest Statement

The authors have declared no competing interest.

